# Co-option of brain isoleucine flux to histone propionylation maintains glioma progenitor states

**DOI:** 10.64898/2026.12.09.772637

**Authors:** Brian Krug, Taylor A. Gatesman, Rodrigo Lopez Gutierrez, Wajih Jawhar, Sarah Graff, Stephanie Stransky, Adam Chatoff, Daniel S. Kantner, Zarmeen Mussa, Varun Sahu, Kristjan H. Gretarsson, Augusto Faria Andrade, Jin Wang, Roberta Noberini, Tiziana Bonaldi, Caterina Russo, Damien Faury, Nikoleta Juretic, Xinjing Xu, Michael D. Taylor, Jian Xu, Nathaniel W. Snyder, Simone Sidoli, Claudia L. Kleinman, Sameer Agnihotri, Nada Jabado, Chao Lu

## Abstract

Whether cancers’ metabolic dependencies are general hallmarks of transformation or derive from developmental identity of origin remains largely unclear. Here, we identify the temporally restricted expression of the branched chain amino acid transaminase BCAT1 in the early oligodendrocyte progenitor cell (OPC) lineage. Unlike ubiquitous mitochondrial BCAT2, BCAT1 sustains glial progenitor states required to appropriately time myelination in the early postnatal period. Diffuse Midline Gliomas bearing Histone H3 Lysine-27-Methionine mutations (H3K27M-DMG) co-opt high BCAT1 activity that specifically accelerates propionyl-CoA synthesis from isoleucine and its accumulation outside the mitochondria. At the specific histone H3 lysine 9 residue, tumor propionylation (H3K9pr) reaches 5-7% of total histone H3 and its abundance exceeds acetylation by up to 8.8-fold, overturning the assumption that non-acetyl histone acylations are too scarce to be regulatory. H3K9pr recruits the ENL YEATS domain and the Super Elongation Complex to sustain glial progenitor programs independently of histone acetylation. Tumor progression is significantly slowed by dietary elimination of BCAAs in mouse models, and physiological isoleucine levels are required to maintain H3K9pr. These results nominate H3K9pr as a chromatin-regulatory output of BCAA metabolism and the dietary restriction of propionyl-CoA-supplying isoleucine as a therapeutic strategy for incurable gliomas.

## Introduction

Stem cells can reside in specific metabolic niches that contribute to sustaining their self-renewal^1,2^. Tissue-specialized nutrient uptake and utilization support core features of stem cell proliferation, stress adaptation, maintenance of lineage identity and niche interactions^3^. Because cancers co-opt and reorganize developmental programs to fuel growth and acquire plasticity, tumor states may likewise depend on metabolic programs inherited or adapted from their tissue lineage-of-origin. The metabolic regulation of normal or malignant stem cell state can be achieved through chromatin states governing transcriptional programs. Crosstalk between cellular metabolic states and chromatin modifications can rapidly and reversibly orchestrate cell-fate transitions and environmental adaptation^4^. Metabolic intermediates, including acetyl-CoA, S-adenosylmethionine, α-ketoglutarate, NAD+, and FAD, are essential substrates or co-factors for chromatin-modifying reactions^5^. However, due to the diversity of inputs shaping the epigenome, whether metabolism-responsive chromatin perturbations are cancer drivers or passengers is largely unaddressed.

H3K27-altered Diffuse Midline Gliomas (DMG) are a distinctive subgroup of brain tumors that are largely pediatric, generally inoperable and arise within the pons, thalamus, and other midline structures. These tumors’ striking oncogenic chromatin reorganization is defined by the initiating genetic driver lesion of a Lys-27-Met mutation in a single histone H3 allele (H3K27M), including *H3F3A* and *HIST1H3B/C* genes, harbored by a majority of tumors^6,7^. This H3K27M ‘oncohistone’ is a dominant negative inhibitor of Polycomb Repressive Complex 2 (PRC2), leading to global reduction of H3K27me2/me3 spreading, together with focal retention of Polycomb repression and expansion of active chromatin marked by H3K27 acetylation^8–13^. These changes disrupt developmental programs of the glial lineage, favoring stem cell growth and self-renewal and impeding oligodendrocyte maturation^13–16^. Consistently, H3K27M-DMGs contain abundant oligodendrocyte progenitor cell (OPC)-like malignant states^17,18^, with tumor progression further shaped by cooperating alterations in the p53 pathway, *ATRX*, *ACVR1*, *PDGFRA*, *EGFR* and structural variants that can amplify *MYC* expression^7,19,20^. Their diffuse anatomical infiltration, immunosuppressive microenvironment and resistance to standard therapies contribute to their dismal prognosis with a median overall survival of approximately 9-12 months from diagnosis^21^.

Previous studies have identified alterations in glucose, glutamine, nucleotide and methionine metabolism in H3K27M-DMGs^22–26^. Many of these features, however, are shared broadly across cancers and are often interpreted as components of pan-cancer metabolic reprogramming^27^. It remains unclear whether tissue-specialized nutrient uptake and metabolism supporting stem-cell or OPC function can be co-opted by tumors such as H3K27M-DMG to facilitate growth and plasticity. Here, using patient-derived isogenic models, developmental atlases, isotope tracing, chromatin profiling and *in vivo* dietary modulation, we identify a lineage-linked branched chain amino acid-to-chromatin axis that couples the H3K27M-maintained progenitor state to histone propionylation and oncogenic transcriptional programs.

## Results

### H3K27M gliomas display elevated BCAA-derived metabolites

We previously generated isogenic models by CRISPR editing of H3K27M alleles in patient-derived lines, in which H3K27M knockout (KO) reverses tumor chromatin remodeling and the differentiation blockade^10,12,13^. These lines retain developmental features of the human tumors in culture and orthotopic xenografts^13,18^, represented by greater fractions of cells resembling radial glial cell (RGC) and OPC states compared to oligodendrocyte and astrocyte states that can be traced along a pseudotime trajectory (**Figure 1A-B, S1A**). We therefore performed liquid chromatography-high resolution mass spectrometry metabolomics on tumor cell cultures (three isogenic pairs of patient-derived lines: BT245, DIPGXIII and HSJ019), xenograft tissues (DIPGXIII and HSJ019) and primary human neural stem cells as additional controls (**Figure 1C-D, S1B**). Across 500-700 detected metabolites, branched chain amino acid (BCAA; leucine, isoleucine and valine)-related metabolites were consistently elevated in H3K27M relative to matched KO states in both cell culture and xenograft tissue (**Figure 1D-G, S1C-D**). H3K27M tumors showed increased BCAAs and the corresponding branched-chain keto acids (BCKAs), with concordant BCKA increases in matched cell cultures (**Figure 1G, S1C**). Several glycolytic intermediates were depleted in xenografts, while subsets of glycosylphosphatidylinositol (GPI)- and polyunsaturated fatty acid (PUFA)-associated metabolites were enriched (**Figure 1E,G**). In cell culture, ceramides and sphingomyelins, major components of myelin lipids, were among the few lipid classes consistently depleted in H3K27M stem-like states (**Figure S1D-F**). Single-cell transcriptomic comparisons similarly showed enrichment of lipid-metabolism genes, including myelin-associated lipid synthesis enzymes, in H3K27M-DMG relative to other pediatric brain tumor entities (**Figure S1G-H**). Together, these data identify BCAA metabolism as a consistent metabolic feature of the H3K27M-maintained oligodendroglial progenitor state and motivate investigation of its functional role.

**Figure 1.**
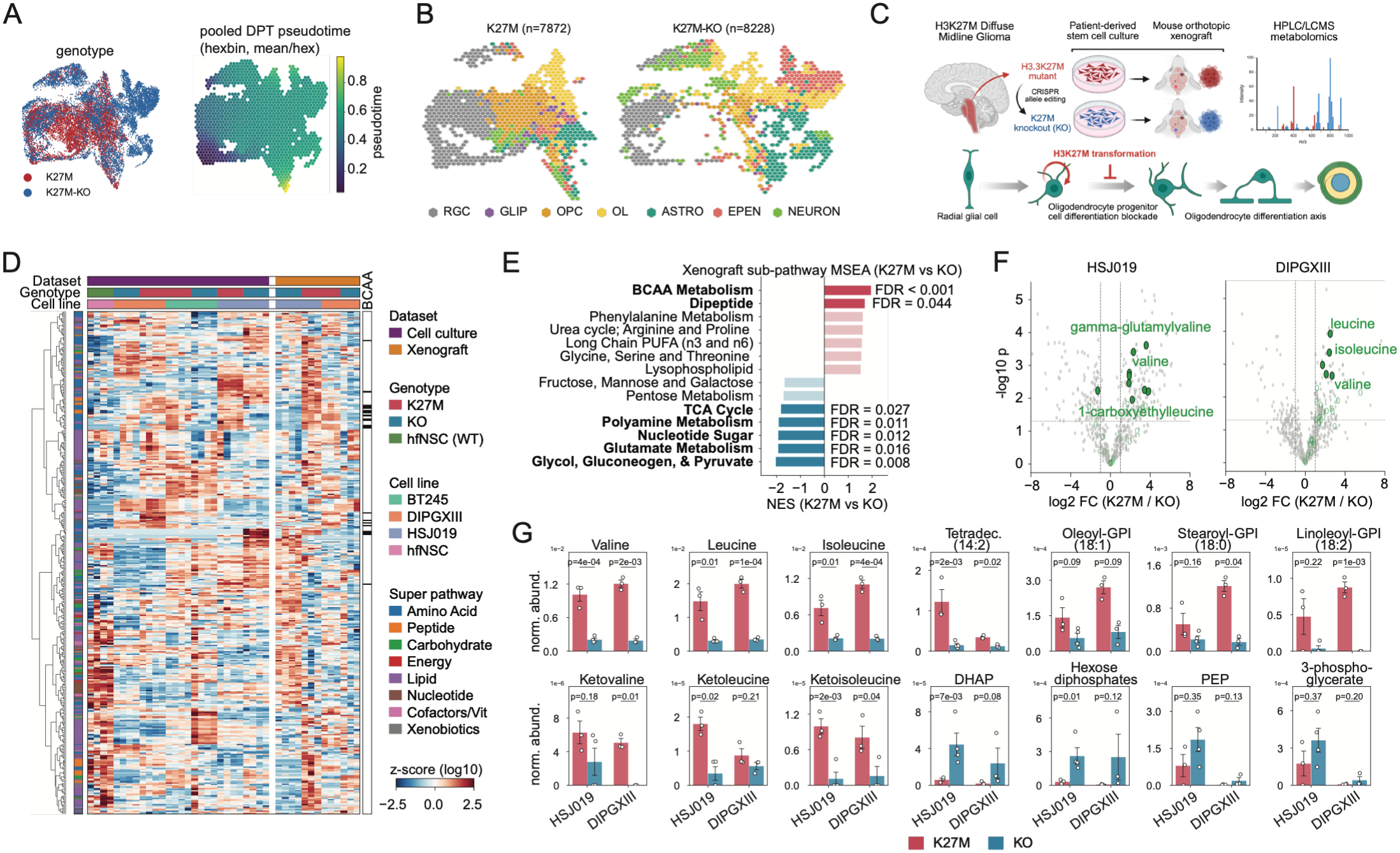
(A) Harmony-integrated UMAP of pooled HSJ019 K27M and K27M-KO cells (n=16,100 cells), colored by genotype and by hexbin-averaged diffusion pseudotime (progenitor to differentiated), with per-genotype pseudotime density and per-bin representation. (B) Shared-grid hexbin of the pooled HSJ019 UMAP split by genotype, each hex colored by its majority lineage label, showing an RGC/OPC progenitor–dominated K27M versus a more differentiated (astrocyte/ependymal/oligodendroglial) K27M-KO. (C) Experimental scheme for metabolomic profiling of patient-derived H3.3K27M DMG cell cultures and xenograft tissue, and their isogenic CRISPR knockout, reflect the H3K27M-imposed oligodendroglial differentiation blockade. (D) Ward-clustered heatmap of 402 metabolite abundances across combined cell culture (n=28 samples; BT245, DIPGXIII, HSJ019 K27M/KO, plus wild-type human fetal neural stem cell) and xenograft (n=13, HSJ019, DIPGXIII K27M/KO) datasets. Values represent normalized abundances with half-minimum imputed, log10-transformed and row z-scored after normalizing cell culture and xenografts separately. Row annotation reflect super-pathway categories and BCAA pathway members. (E) Metabolite-set enrichment across sub-pathways (Metabolon) in xenografts of K27M versus KO genotypes. Normalized enrichment scores (NES) represent positive enrichment in K27M (red), with significant pathways in bold by FDR<0.05 (Benjamini-Hochberg). (F) Volcano plots of metabolites in K27M vs KO xenografts for DIPGXIII (650 metabolites) and HSJ019 (618 metabolites). Green points label BCAA-pathway metabolites, dashed lines mark p=0.05 and log2FC=±1 (G) Xenograft abundances of BCAAs and branched chain keto acids, and lipid and glycolytic intermediates depleted in K27M tumors. Bars are mean ±SEM with individual tumors overlaid, n=3 per genotype per line. Statistics: (F,G) Welch’s unequal-variance two-tailed t-test on log10-transformed, half-minimum-imputed abundances, p values are unadjusted and shown above each comparison. (E) Benjamini-Hochberg FDR. (F) Per-metabolite Welch’s two-sample t-test (unequal-variance) and significance by BH-FDR < 0.05 and |log2FC| > 1. See also **Figure S1**.

### Glial lineages shaped by oncogenic stimuli selectively amplify BCAT1

To define metabolic dependencies associated with this H3K27M-maintained progenitor state, we performed a 28-day negative-selection CRISPR KO screen targeting 2,981 metabolic genes^28^ in H3K27M and matched KO cells (**Figure 2A-B**). H3K27M cells showed preferential dependence on isoprenoid and fatty-acid synthesis pathways, including selective dependencies in *OXSM*, *HSD17B12* and *AGAPT1*, together with branched-chain amino acid transaminase 1 (*BCAT1*) that ranked among the strongest H3K27M-preferential dependencies (**Figure 2B, S2A**). The paralog *BCAT2* gene had neutral effects, and neither *BCAT1* nor *BCAT2* scored as dependencies in H3K27M-KO cells (**Figure 2B**). We reproduced the preferential effect of BCAT1 depletion in three independent isogenic models (**Figure 2C, S2B**). H3K27M lines also expressed more BCAT1 protein than matched KO cells, whereas BCAT2 was either lower (BT245, HSJ019) or unchanged (DIPGXIII) (**Figure 2D**). Withdrawal of EGF and bFGF stem-cell factors reduced BCAT1, but not BCAT2, in association with differentiation (**Figure S2C**). Xenograft transcriptomes similarly showed higher BCAT1 expression in H3K27M tumors, together with subsets of lipid-biosynthetic genes including *SQLE* and *MSMO1* (**Figure S2D-E**). These findings link BCAT1 specifically to the progenitor state maintained by H3K27M independently from BCAT2.

**Figure 2.**
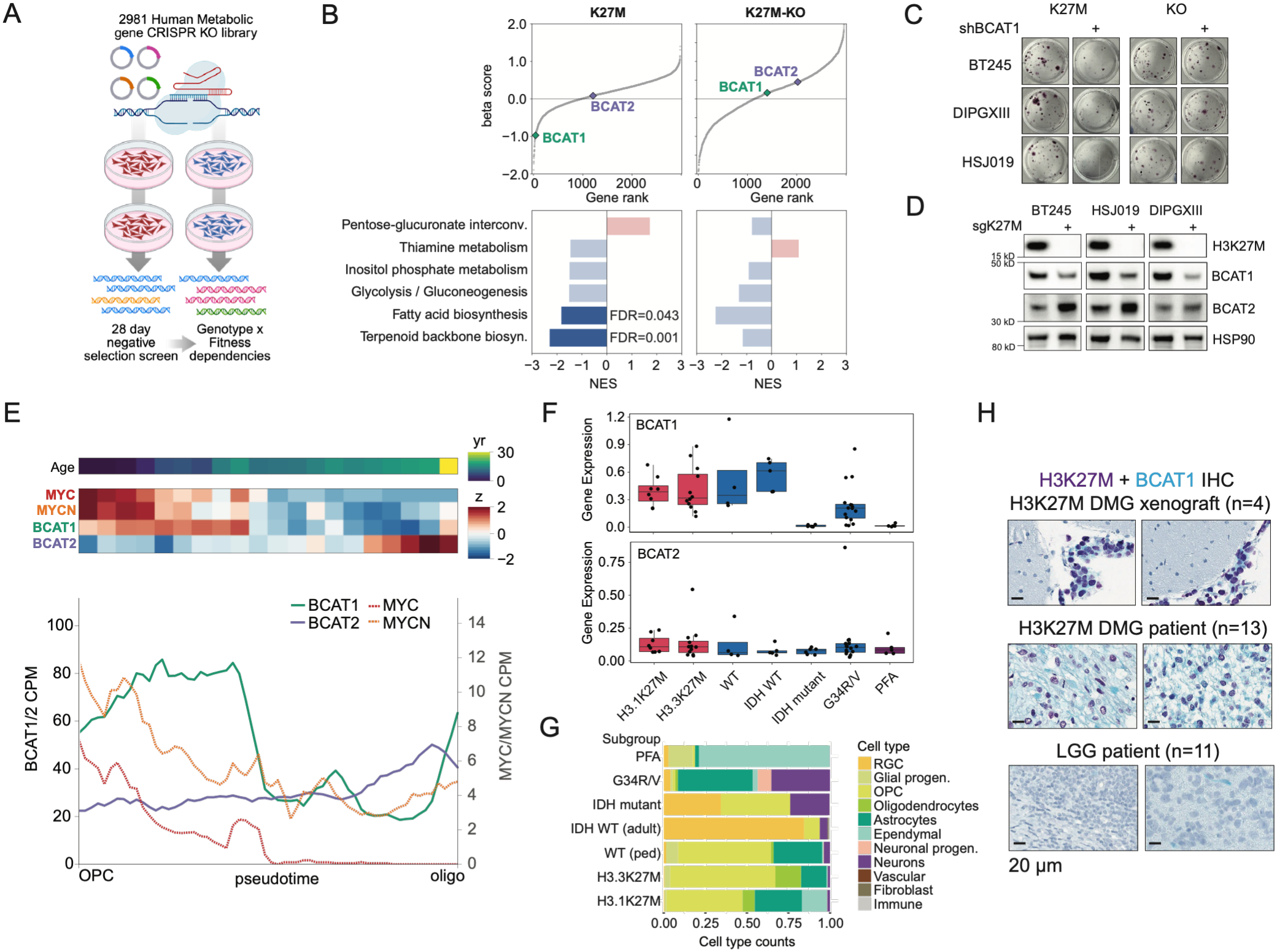
(A) Schematic of metabolism-focused CRISPR screen in K27M and KO genotypes testing 2981-gene set over 28 days. (B) Top: MAGeCK MLA beta scores ranking all genes in K27M (left) and KO (right) lines for DIPGXIII where negative scores indicate depletion over initial time point. Bottom: metabolic pathway enrichment (KEGG panel) across gene lists plotted by NES and FDR<0.05 indicated in bold. (C) Clonogenic growth in 3 lines of K27M and KO genotypes by lentiviral transduction of shRNAs targeting BCAT1 (shBCAT1) or control (non-targeting; NT). Representative wells of n=3 independent replicates, quantified in **Figure S2B**. (D) Immunoblots for H3K27M, BCAT1, BCAT2 in 3 lines for K27M and KO genotypes. HSP90, loading control. (E) Expression of BCAT1, BCAT2, MYC and MYCN across a human oligodendroglial-lineage pseudotime axis, from pseudobulk single cell data. Top row depicts z scored heatmap and donor age annotation. Source data: Velmeshev et al., 2023; see Methods. (F) BCAT1 and BCAT2 expression across pediatric and adult glioma subgroups. Boxes show median and interquartile range with whiskers to 1.5xIQR; each point is one patient tumor. (G) Malignant cell composition of each subgroup projected from cell types of normal brain development references. (H) Dual immunohistochemistry for H3K27M (purple) and BCAT1 (cyan) in xenografts (n=4), H3K27M DMG patient tumors (n=13) and low-grade glioma tumors (n=11). Scale bars, 20 µm.

We next asked whether this association reflects a normal developmental program by analyzing human atlases spanning early embryos to adult brain. *BCAT1* was broadly detected in the early post-gastrulation embryo and became lineage restricted 7-9 weeks postconception (W7-9), unlike the more stably expressed *BCAT2* (**Figure S2F-G**). When OPCs arise by W9-12, they stood out as the most *BCAT1* highly-expressing cell type; 4.8-fold higher than other neural populations (**Figure S2G**). After the emergence of each glial lineage’s progenitor state in second trimester brain, *BCAT1* and *BCAT2* showed largely reciprocal lineage enrichment: *BCAT1* was highest in OPC and radial-glial/glial-progenitor populations, whereas *BCAT2* was relatively enriched in astrocytes and moderately rose during oligodendrocyte maturation (**Figure 2E, S2H-I**). *BCAT1* expression decreased as OPCs matured to oligodendrocytes in three independent reference datasets (**Figure S2I**)^29–31^. The developmental window in which OPCs emerge associated with higher *MYC* and *MYCN* expression (**Figure 2E**), consistent with previous evidence that Myc can regulate *BCAT1* expression^32^. Thus, *BCAT1* marks a developmentally early glial progenitor program that is retained in H3K27M-DMG.

We then surveyed *BCAT1/2* expression across pediatric and adult glioma entities, including IDH/histone wild-type tumors, IDH-mutant gliomas, H3G34R/V high-grade gliomas and posterior fossa group A ependymomas (PFA-EPN) (**Figure 2F-G, S2J**). *BCAT2* expression was comparatively low and relatively uniform across tumor groups. *BCAT1*, in contrast, was high in selected glial tumor entities, including pediatric and adult IDH-wild-type gliomas and H3.1/H3.3-K27M DMGs, and lower in H3G34R/V tumors with interneuron/astrocyte-like states^33^ (**Figure 2F-G**). Notably, PFA-EPN expresses EZHIP and shares global H3K27me3 loss with H3K27M-DMG^34^, yet BCAT1 expression remained very low. This contrast argues that BCAT1 abundance is not a simple consequence of PRC2 inhibition by H3K27M/EZHIP, but instead reflects the lineage and cell-state context in which Polycomb dysfunction occurs. We further confirmed strong and widespread BCAT1 immunoreactivity in H3K27M-DMG patient tissue (n=13) and xenografts (n=4), significantly exceeding the sparse staining observed in low-grade gliomas (n=11) (**Figure 2H**). Together, these data suggest co-option and amplification of an endogenous early glial progenitor program marked by robust BCAT1 expression in multiple high-grade brain tumors including H3K27M-DMG.

To examine regulatory programs associated with this state, we generated CAGE-seq maps of transcription initiation at base-pair resolution in our isogenic models. Motif analysis of differentially used promoters identified SREBF2 motifs and MYC/MYCN E-box sequences among the most significantly enriched features around H3K27M-associated transcripts (**Figure S2K**). This is consistent with the previously reported enrichment of enhancer features at *MYC* at its target genes previously described in H3K27M-DMG and with recurrent structural rearrangements that increase *MYC* expression^12,20^. The *BCAT1* promoter showed broad transcription initiation over approximately 200 bp and contained both a Myc-binding E-box and an EGR1-binding GC-box motif (**Figure S2L**). MYC knockdown in BT245 reduced BCAT1 expression (**Figure S2M**), supporting a contribution of Myc to *BCAT1* promoter regulation in the tumor progenitor state. Together with the CRISPR and xenograft data, these results link *BCAT1* expression to Myc-associated progenitor and lipid-synthesis programs as an indirect consequence of H3K27M-mediated impairment of glial differentiation.

### BCAT1 maintains progenitor states of the early oligodendroglial lineage

BCAT1 and BCAT2 have each been implicated in cancer, but the physiological role of tissue-restricted BCAT1 expression remains incompletely understood^35–37^. We generated homozygous *BCAT1* CRISPR KO lines in four patient models and observed loss of Myc together with acquisition of the differentiation marker myelin basic protein (MBP), consistent with the proliferative defect observed in the CRISPR screen (**Figure 3A**). To distinguish early consequences from long-term adaptation, we analyzed gene expression changes following inducible *BCAT1* shRNA knockdown. By day 7, transcriptomes from two independent lines showed concordant loss of proliferating stem cell RGC and OPC signatures with gain of astrocytic and newly forming oligodendrocyte programs (**Figure 3B**). BCAT1 depletion also reduced sterol, terpenoid, coenzyme-A and fatty-acid metabolism programs while increasing pathways associated with glial extracellular-matrix remodeling (**Figure 3C, S3A**). Thus, BCAT1 contributes to maintenance of the proliferative, lipid-synthesizing anabolic glial progenitor state that is retained in DMG.

**Figure 3.**
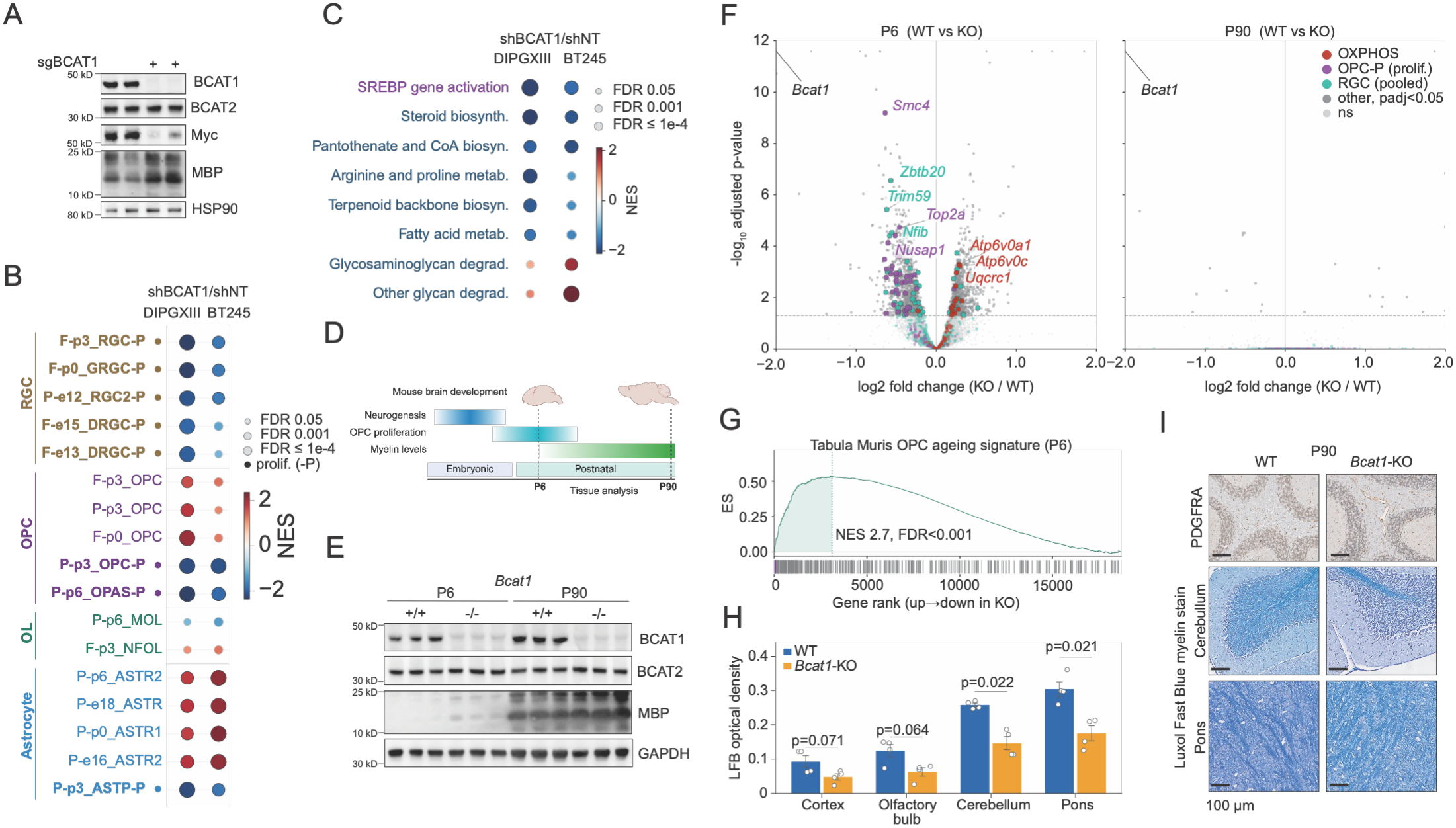
(A) Immunoblots for BCAT1, BCAT2, Myc and MBP in BT245 clones targeted with or without sgRNAs for BCAT1. HSP90, loading control. Representative of n=2 independent experiments. (B) Gene-set enrichment of brain cell-state signatures (BrainDex) in shBCAT1 vs shNT RNA-seq, top signatures (up to 5) concordant between DIPGXIII and BT245. Dot color shows NES (blue=shBCAT1 depleted), size FDR and dots marking proliferative (-P) states. (C) Metabolic and lipogenic gene sets for shBCAT1/shNT, plotted as in (B). (D) Periods of brain cell type development across mouse ages, and time points of tissue collection (P6, P90). (E) Immunoblots for BCAT1, BCAT2, MBP in *Bcat1+/+* (WT) and *Bcat1-/-* (KO) mid/hindbrain tissue at P6 and P90. GAPDH, loading control. n=3 mice per genotype per age. Quantification in **Figure S3B**. (F) Volcano plots of differential gene expression in KO vs WT tissue at P6 and P90, coloring points for OXPHOS (red), proliferative OPC (purple) and pooled RGC (teal) gene sets; dark gray for other genes with padj <0.05. DGE by DESeq2/PyDESeq2 with BH adjustment, n=3-4 mice per genotype per age. (G) GSEA running enrichment plot for Tabula Muris OPC aging signature at P6 in KO vs WT ranked gene list. (H) Luxol fast blue optical density in brain regions at P90. Bars are mean ± SEM of per-animal means with individual animals overlaid; n=4 mice. p values are Welch’s unpaired two-tailed t-test on per-animal means, Holm-corrected across the four regions. (I) Immunohistochemistry and LFB staining of cerebellum and pons at P90 for WT and KO mice. Scale bars, 100 µm. Representative of n=4 mice per genotype. See also **Figure S3**.

We next examined whether BCAT1 also contributes to normal oligodendroglial development. Midbrain-hindbrain tissue from *Bcat1* homozygous KO mice was analyzed at P6 during a period of active OPC expansion, and at P90 after mature myelination (**Figure 3D**). Despite grossly normal brain morphology and preserved BCAT2 expression, *Bcat1*-KO brains showed a modest precocious increase in MBP at P6 (**Figure 3E, S3B**). Transcriptomes from the same tissue showed reduced proliferating RGC/OPC signatures, enrichment of an OPC-aging program and metabolic shifts that included increased oxidative phosphorylation (OXPHOS) and 2-oxocarboxylic-acid handling (**Figure 3F-G, S3C**). Most transcriptional differences resolved by P90, indicating a strong developmental-stage dependence (**Figure 3F**). Nevertheless, Luxol fast blue staining at P90 revealed reduced myelin density, particularly in cerebellar white matter tracts and the pons, despite similar PDGFRA staining (**Figure 3H-I**). Intriguingly, a human patient with biallelic *BCAT1* variants has also been reported to show hypomyelination and abnormal white-matter imaging^38^. The combination of early MBP gain with later myelin loss is therefore consistent with altered timing and fidelity of oligodendroglial maturation: premature acquisition of differentiation features does not lead to abnormal mature myelin deposition. These data support a role for BCAT1 in developmental progression of the oligodendroglial lineage, although we note that the global knockout does not distinguish cell-autonomous from systemic contributions.

Because BCAAs, particularly leucine, can activate mTOR signaling^39^, and BCAT1 has been linked to mTORC1 in other cancers^40^, we investigated whether this pathway could explain the glial differentiation phenotype. BCAT1 loss did not consistently alter ribosomal protein S6 phosphorylation (Ser235/236) in glioma cells or mouse brain. Furthermore, while the transamination of BCAAs by BCAT1/2 to their corresponding branched-chain α-keto acids (BCKAs) converts α-ketoglutarate into glutamate, H3K27M status did not consistently change α-ketoglutarate, glutamate or oxidized/reduced glutathione pools (**Figure S3D-H**). BCAT1 depletion did not significantly induce oxidative-stress-responsive transcriptional programs (**Figure S3I**). These findings point to mechanisms beyond canonical mTORC1, α-ketoglutarate or glutathione synthesis pathways as mediators of the BCAT1-dependent glial progenitor state.

### Glioma stem cells drive elevated conversion of isoleucine to propionyl-CoA

Downstream of BCAT1/2, BCKAs can undergo irreversible oxidative decarboxylation by the branched-chain α-keto acid dehydrogenase (BCKDH) complex to generate diverse acyl-CoA derivatives (**Figure 4A**), which can be oxidized or supply biosynthetic pathways. We sought to measure how glioma stem cells with high BCAT1 route carbon flux to downstream acyl-CoA pools. We traced [U-13C]leucine, [U-13C]isoleucine and [U-13C]valine individually to quantify each proximate isotopologue (M+4/M+5) and their downstream derivatives (M+2 acetyl-, M+3 propionyl-, M+3 succinyl-, M+2 HMG-CoA) among H3K27M and KO lines of BT245 and DIPGXIII. Among all three BCAAs, only isoleucine fed substantially into an acyl-CoA pool that differed by H3K27M status; labeling of propionyl-CoA was elevated in BCAT1-high H3K27M lines relative to KO in both models (**Figure 4B**). In contrast, valine and leucine did not substantially contribute to acyl-CoAs beyond M+4 isobutyryl-CoA or M+5 isovaleryl-CoA, respectively (**Figure 4B**). When examining the resultant steady-state abundances of these metabolite pools, only propionyl-CoA showed consistent elevation in H3K27M tumor cells (**Figure 4C**). To mechanistically address tumors’ specific BCAT1 dependency originating from OPC self-renewal, we traced each [U-13C]BCAA at early time points (day 7) following BCAT1 shRNA knockdown. Propionyl-CoA abundance and labeling by isoleucine dropped significantly after BCAT1 loss (**Figure 4D**), while flux of valine and leucine branches was redirected to respective C4/C5 acyl-CoAs, consistent with retained BCAT2 protein (**Figure 2D, 5F**). We validated this effect was not an artifact of supraphysiological medium; in Human Plasma-Like Medium containing 5.9x less isoleucine than DMEM-F12, the H3K27M/KO difference in propionyl-CoA labeling widened to 6.0-fold (**Figure S4A**).

**Figure 4.**
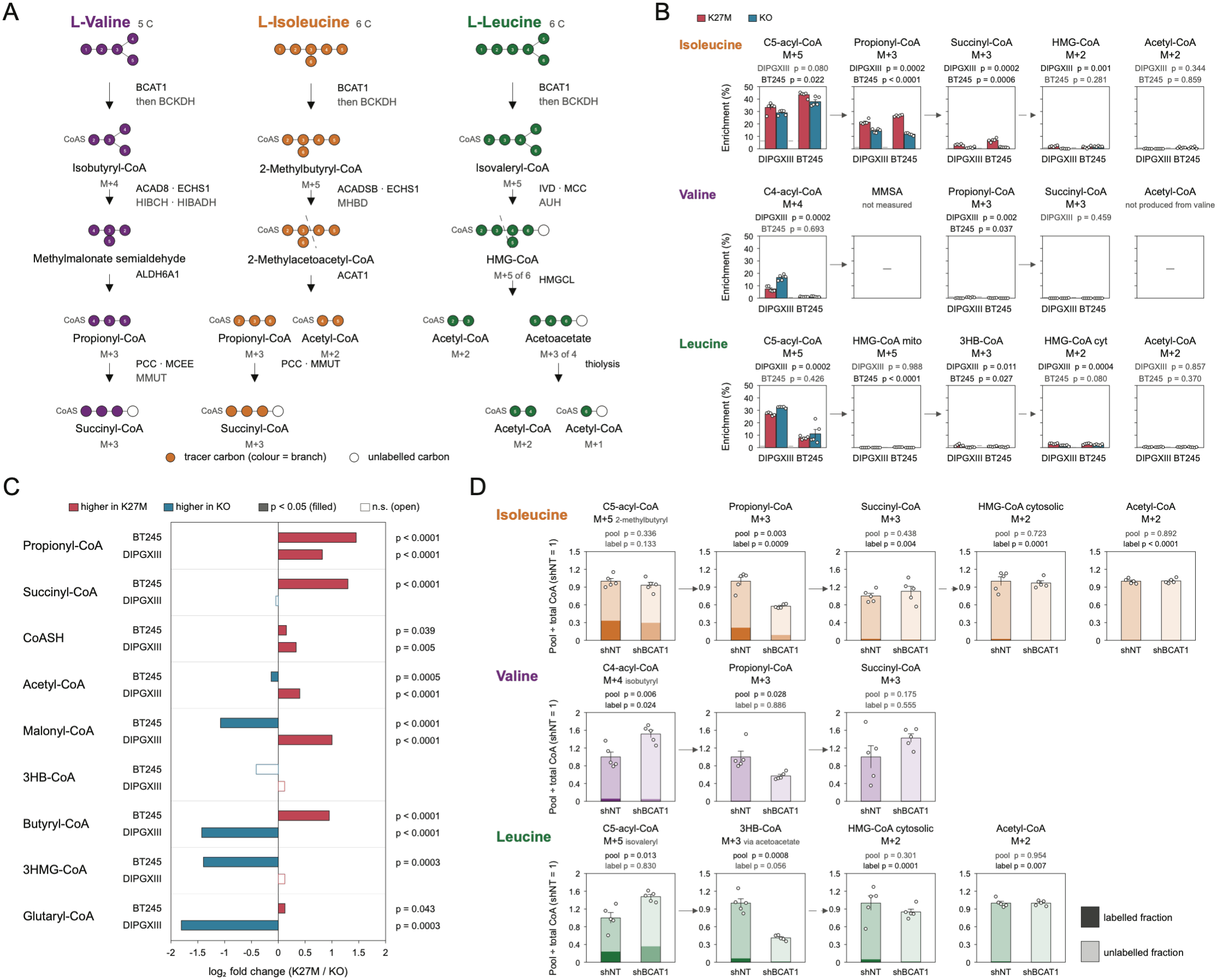
(A) Schematic of atom-resolved map of BCAA carbon into short chain acyl-CoAs. Enzymes catalyzing each step are represented, showing positions of tracer carbons (filled circles) and unlabeled carbon (empty circle). (B) Measured enrichment of [U-13C]leucine/isoleucine/valine labeled isotopologues represented as percentage of that species’ total pool. H3K27M (red) and KO (blue) data points are shown for BT245 and DIPGXIII, n=5 replicates with Welch’s two-tailed t-test above each H3K27M/KO pair. (C) CoA pool composition in H3K27M/KO, represented by log2 fold change for each species in BT245 and DIPGXIII lines from n=5 replicates. (D) Pool size and labeled fraction of each BCAA branch comparing shNT vs shBCAT1 (early knockdown time point). Bar height represent species’ summed peak area divided by the sample’s total CoA pool, scaled so shNT=1.00 at each node. Shaded fractions represent labeled abundances. Two Welch two-tailed p values are given per node: “pool” on the normalized pool and “label” on the natural-abundance-corrected isotopologue percentage from n=5 replicates.

Propionyl-CoA can arise from isoleucine, valine, methionine, threonine, cholesterol and branched or odd chain fatty-acid metabolism^41,42^, but downstream fates in the tricarboxylic acid cycle or biosynthesis remain unexplored. To interrogate whether our BCAA catabolic flux patterns may be more broadly relevant in human gliomas, we analyzed comprehensive metabolomics profiles of adult glioma patient tissues, where it has been shown that IDH-wild-type high-grade glioma (HGG) express high levels of BCAT1, compared to IDH-mutant glioma in which BCAT1 is epigenetically silenced^36^ alongside normal brain tissue (**Figure 2F, S4B**). In this small tissue cohort, pathway analysis showed enrichment of BCAA-, fatty-acid- and acylcarnitine-associated metabolites in IDH-wild-type HGG relative to both normal brain and IDH-mutant HGG (**Figure S4C-E**). Gamma-glutamylisoleucine and ketoisoleucine were among the select few metabolites elevated in IDH-wild-type HGG, and 2-methylbutyrylcarnitine and propionylcarnitine directly downstream of ketoisoleucine showed the strongest relative increases (**Figure S4D-F**). As acylcarnitines are proxies for acyl-CoA species^43^, these patterns are concordant with the enhanced isoleucine-to-propionyl-CoA flux observed in our isogenic DMG models and supports specific changes to BCAA-derived acyl-CoA routing in BCAT1-high gliomas. Considering this data, we re-examined BCAA metabolic enzymes throughout differentiation trajectories of xenograft cell populations. Coinciding with *BCAT1* enrichment in H3K27M stem cell compartments were the core propionyl-CoA generative enzymes (*ACAD8*, *ECHS1*, *HADHA*, *HSD17B10*, *ACAT1*), whereas the propionyl-CoA degrading enzymes were either H3K27M-depleted (*PCCB*, *MCEE*) or differentiation-biased (*PCCA*, *MMUT*; late pseudotime) (**Figure S4F**). This stem cell-enriched gene expression pattern contributes to explaining glioma accumulation of propionyl-CoA/carnitine levels with reduced conversion to succinyl-CoA.

### H3K9 propionylation exceeds acetylation and recruits the Super Elongation Complex

The increased propionyl-CoA pool prompted us to examine whether BCAT1-dependent BCAA flux could influence histone propionylation^44^. We therefore profiled eight histone acyl PTMs; acetylation, propionylation, butyrylation, hydroxyisobutyrylation, succinylation, crotonylation, malonylation and glutarylation, together with regulatory lysine methylation. As expected, acetylation was the dominant acyl PTM across many H3 and H4 sites (**Figure 5A**). In contrast, the H3K9 site showed a distinct pattern: H3K9 propionylation (H3K9pr) represented 5-7% of total H3 and was 4.8-8.8-fold more abundant than H3K9 acetylation in BT245 and DIPGXIII tumor stem cell histone lysates (**Figure 5A, S5A**). This site preference is consistent with biochemical studies showing that the KAT2A/GCN5 enzyme can readily accommodate propionyl-CoA substrates as lysine propionyltransferase^45,46^. Normal adult mouse brain also contained more H3K9pr than H3K9ac, although at lower H3K9pr abundance than human glioma cells (**Figure 5B**), demonstrating physiological relevance of H3K9pr *in vivo* beyond cell cultures.

**Figure 5.**
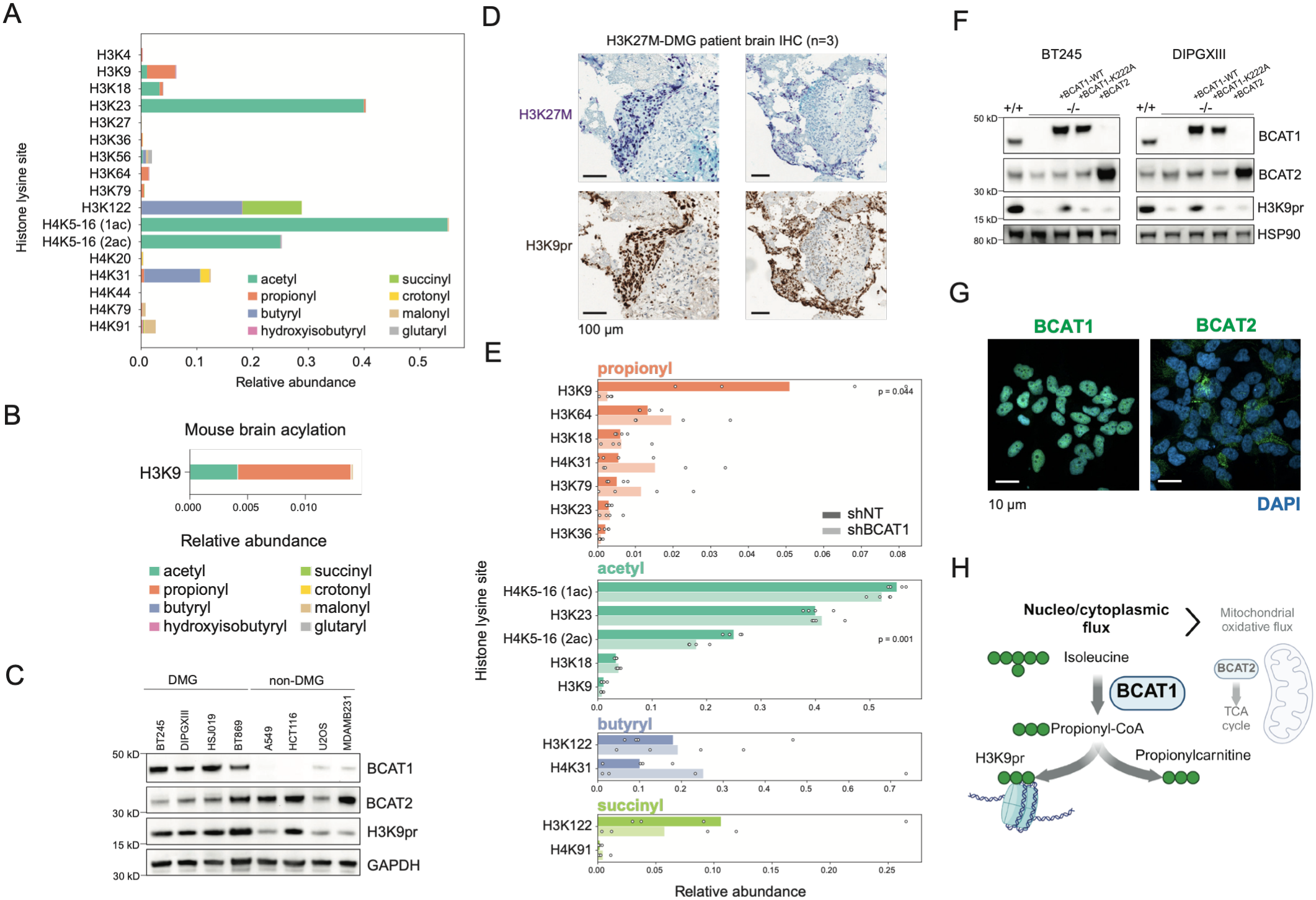
(A) Histone mass spectrometry in BT245 for 8 acyl PTMs, bars showing mean (n=4 replicates) abundances as ratio of total H3/H4 modification states. (B) As in (A), for H3K9 site of WT mouse brain (P90, n=3 animal replicates). (C) Immunoblots for BCAT1, BCAT2, and H3K9pr across 4 DMG and 4 non-DMG cancer cell lines in equivalent basal media (DMEM-F12). GAPDH, loading control. Quantification in **Figure S5E**. (D) Immunohistochemistry staining for H3K27M (purple, top) and H3K9pr (brown, bottom) in patient brain tissue with representative images samples from n=3 samples. (E) Most abundant acyl PTM levels in BT245 shNT and shBCAT1 (day 7) lines in 4 replicates, with significant changes reporting p values from Welch’s t-test. (F) Immunoblot for BCAT1, BCAT2, and H3K9pr in 2 lines with WT (unedited), BCAT1-KO, and rescue re-expression of BCAT1-WT, K222A (catalytic dead mutant) and BCAT2. HSP90, loading control. Blot performed once per line. (G) Representative immunofluorescence imaging in BT245 for BCAT1 and BCAT2 staining (green) and DAPI (blue). Scale bar, 10 µm. (H) Model of nucleo/cytoplasmic BCAT1 producing localized isoleucine flux to propionyl-CoA, resulting in H3K9pr and propionyl-carnitine, in contrast to mitochondrial BCAT2. See also **Figure S5**.

We identified and validated specific antibodies that could discriminate H3K9pr and H3K9ac (**Figure S5B**). H3K9pr levels were enriched in the BCAT1-expressing stem cell state and largely lost during differentiation (**Figure S5C**). Across four DMG and four non-DMG cancer lines maintained in the same basal medium, higher BCAT1 abundance in the DMG lines coincided with higher H3K9pr, whereas BCAT2 did not show the same association (**Figure 5C, S5D**). In patient tissue, tumor regions identified by H3K27M staining revealed consistently enriched H3K9pr immunoreactivity, unlike adjacent non-tumor tissue (n=3), indicating cell type specificity of elevated H3K9pr chromatin states (**Figure 5D**). BCAT1 depletion reduced H3K9pr in four DMG models without substantial reductions in H3K9ac or H4 acetylation detected by immunoblotting or mass spectrometry profiling of acetylation, butyrylation and succinylation at other regulatory sites (**Figure 5E, S5E-G**), consistent with no changes to the acetyl-CoA pool (**Figure 4D**). Loss of H3K9pr occurred without consistent changes to H3K9 methylation states (H3K9me1/me2/me3), arguing that chromatin is altered directly by propionyl-CoA availability instead of indirectly by changes in heterochromatin formation (**Figure S5H**). Re-expression of wild-type BCAT1 partially rescued H3K9pr after BCAT1 loss, whereas the catalytic-dead BCAT1-K222A mutant or BCAT2 did not (**Figure 5F**). Immunofluorescence showed strong BCAT1 localization in the nucleus, whereas BCAT2 displayed the punctate cytoplasmic pattern expected for a mitochondrial enzyme (n=4 lines; **Figure 5G, S5I**). Nuclear localization of BCAT1 has been reported in other cell contexts^47^, and is consistent with tumor histology (**Figure 2H**). Quantitative proteomics of isolated nuclei detected BCAT1 together with isoleucine-catabolizing enzymes (**Figure S5J**). Despite largely conserved protein sequences, BCAT1 lacks BCAT2’s N-terminal transit peptide region (**Figure S5K-M**). Together, these data identify a BCAT1-catalysis-dependent propionyl-CoA pool that is functionally coupled to tumor histone propionylation specifically focused at H3K9 (**Figure 5H**).

Acylation of H3K9 serves to recruit the Super Elongation Complex (SEC) via the YEATS domain in ENL (MLLT1) or AF9 (MLLT3)^48–50^. Unlike bromodomains, YEATS domains showed binding preference for propionyl and crotonyl-lysine compared to acetyl-lysine^51–53^, raising the possibility for amplified H3K9pr to regulate transcription via SEC recruitment. Genome-wide H3K9pr CUT&RUN signal strongly correlated with H3K4me3 and ENL and was less correlated with enhancer-associated H3K4me1/H3K27ac (**Figure 6A, S6A**). H3K9pr and ENL signal enrichment was correlated in bin analysis genome-wide (**Figure 6B**), consistent with their co-occupancy at active promoters. BCAT1 depletion reduced ENL levels in salt-fractionated chromatin without changing whole-cell ENL abundance, whereas the acetyl-lysine reader BRD4 was less affected (**Figure 6C, S6B**). Airyscan imaging likewise showed reduced nuclear ENL foci after BCAT1 loss or tumor-cell differentiation (**Figure 6D, S6C-D**). These data support a tight association between BCAT1-dependent H3K9pr and ENL/SEC chromatin occupancy, although H3K9pr may not be the exclusive ENL-recruiting signal. Consistent with functional importance of ENL acyl-lysine recognition, the ENL YEATS-domain-obstructing probe TDI-11055^54,55^ reduced clonogenic self-renewal and RNA polymerase II Ser2 phosphorylation in DMG cells (**Figure 6E-F, S6E**), underscoring ENL-SEC recruitment as a requirement to maintain tumor levels of elongating Pol II. Rank-based analysis identified 472 high-ENL promoters defined by the inflection of the promoter-occupancy curve. These promoters were enriched for glial progenitor and mevalonate/isoprenoid lipid synthesis genes (**Figure 6G, S6F**), the same categories depleted in transcriptomes upon BCAT1 loss (**Figure 3B-C**). Reference-normalized CUT&RUN showed that BCAT1 loss was accompanied by broad decreases in promoter H3K9pr and ENL, with a greater loss of H3K9pr at genes downregulated in RNA-seq data (**Figure 6H-I**). Changes in H3K9pr also tracked with changes in H3K4me3, including at the lipid synthesis gene *HSD17B11* (**Figure 6J-K, S6G-H**). Thus, BCAT1-dependent propionylation is coupled to SEC-associated transcriptional programs that sustain the anabolic glial progenitor state.

**Figure 6.**
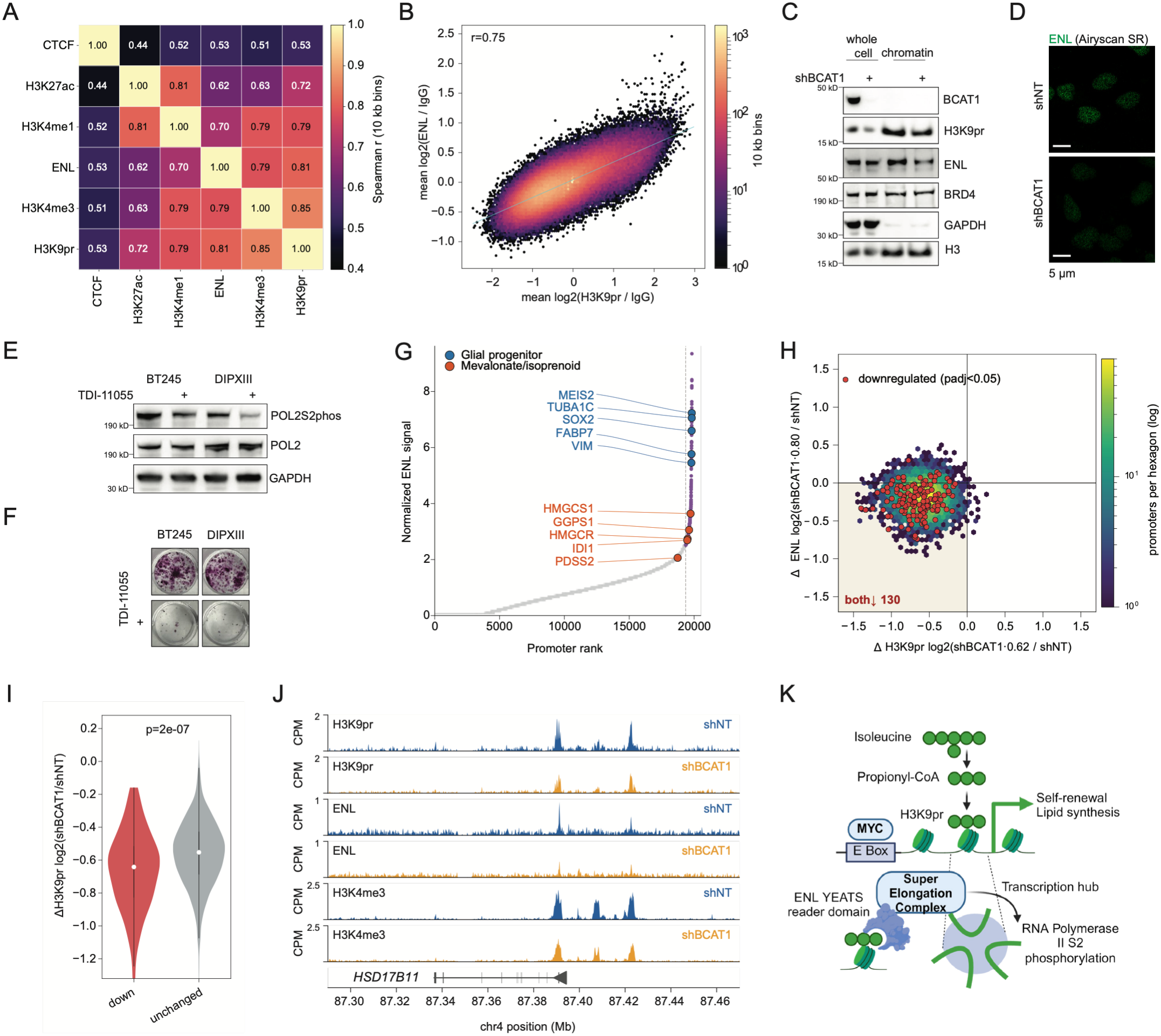
(A) Genome-wide Spearman correlation between CUT&RUN signals for CTCF, H3K27ac, H3K4me1, ENL, H3K4me3 and H3K9pr in 10-kb bins of DIPGXIII cells. (B) Density of scatter of mean log2(ENL/IgG) against mean (log2(H3K9pr/IgG) in 10-kb bins. Color is bin count; Pearson r=0.75. (C) Immunoblot of BCAT1, H3K9pr, ENL, BRD4, GAPDH, H3 in whole cell lysates and chromatin fractions of shNT and shBCAT1 lines of DIPGXIII. Quantification in **Figure S6B**. (D) ENL immunofluorescence (Airyscan super-resolution) in shNT vs shBCAT1 cells, DIPGXIII representative images of n=3 replicates. Scale bar, 5 µm. Quantification in **Figure S6C**. (E) Immunoblots for RNA Polymerase II Ser2 phosphorylation and total Polymerase II in 2 lines treated with ENL YEATS inhibitor TDI-11055. GAPDH, loading control. Quantification in **Figure S6E**. (F) Clonogenic growth of 2 lines with and without TDI-11055 treatment. Representative well of n=3 independent experiments. (G) ENL signal at protein-coding promoters, ranked; past inflection point marks super-enhancer-like inflection. Glial progenitor (blue) and mevalonate/isoprenoid genes (orange) are enriched in top-ranked promoters and labeled. (H) Change in promoter ENL against change in promoter H3K9pr upon BCAT1 knockdown. Color is promoter density per hexagon, red points are gene promoter significantly downregulated by RNA-seq (p-adj<0.05). (I) Change in H3K9pr at promoters of downregulated genes (RNA-seq) versus unchanged genes. Violins show distribution; white point, median; thick bar, IQR; thin whisker, 1.5x IQR range. p value from one-sided Mann-Whitney U test. (J) CUT&RUN tracks (CPM) for H3K9pr, ENL, and H3K4me3 comparing shNT versus shBCAT1 at the *HSD17B11* locus (downregulated gene) in hg38 coordinates. (K) Model of BCAT1-derived H3K9pr at H3K27M-enhanced transcriptional landscape recruiting ENL reader domains to nucleate hubs of Super Elongation Complex. See also **Figure S6**.

### Dietary BCAA restriction reduces H3K9pr and slows glioma progression

Because BCAAs are diet-derived essential amino acids, we next tested whether systemic BCAA availability influences DMG progression *in vivo* (**Figure 7A-B**). BCAA serum levels can be modulated by diets using medical foods in clinical use in humans with the genetic disorders Branched Chain Ketoaciduria (Maple Syrup Urine Disease; MSUD) where BCAAs are entirely removed, and propionic acidemia (PA) and methylmalonic acidemia (MMA) where isoleucine, valine, methionine and threonine are restricted^56,57^. We applied custom-formulated diets with mouse chow either removing leucine, isoleucine and valine or isoleucine and valine, while maintaining equivalent macronutrient and protein levels with other amino acids and glycine (**Figure 7A**). Total BCAA restriction (BCAAr) could be effectively tolerated by C57BL6 mice for over 90 days, whereas isoleucine/valine restriction could not. We therefore applied the BCAAr diet to immunocompetent murine DMG allografts derived from *in utero* delivery of H3.3K27M and *Trp53* KO (2-hit; KP) or from the same lesions together with shRNA-*Atrx* and *Pdgfra* overexpression (4-hit; KAPP)^58^. Mice received the diet for two weeks before tumor-cell engraftment and remained on diet until endpoint (**Figure 7A**). Application of BCAAr significantly prolonged survival in both models, with median extensions of 26-27 days (66-67%), effects consistent in cohorts of both sexes (**Figure 7B-C, S7A**). Endpoint tumors from BCAAr groups showed reduced OPC/RGC/Glial progenitor gene expression signatures and increased oligodendroglial differentiation programs (**Figure 7C-D**), together with lower cholesterol/fatty-acid synthesis, BCAA degradation and propionate-handling signatures (**Figure 7E, S7B**). Using CUT&RUN from dissociated tumor tissue nuclei at study endpoint, we observed H3K9pr to be broadly reduced across the genome in BCAAr cohorts, including at many lipogenesis-associated promoters whose expression also trended downward (**Figure 7F, S7C**). Previously generated scRNA-seq data from this model ^58^ showed that fatty-acid metabolism gene expression was enriched in a subset of malignant OPC-like cells and less expressed in neuronal populations and cycling tumor cells (**Figure S7D**). Together, these data suggest that DMG lipogenic programs are not shut down due inherently to a loss of proliferation, but instead as response to BCAA nutritional depletion.

**Figure 7.**
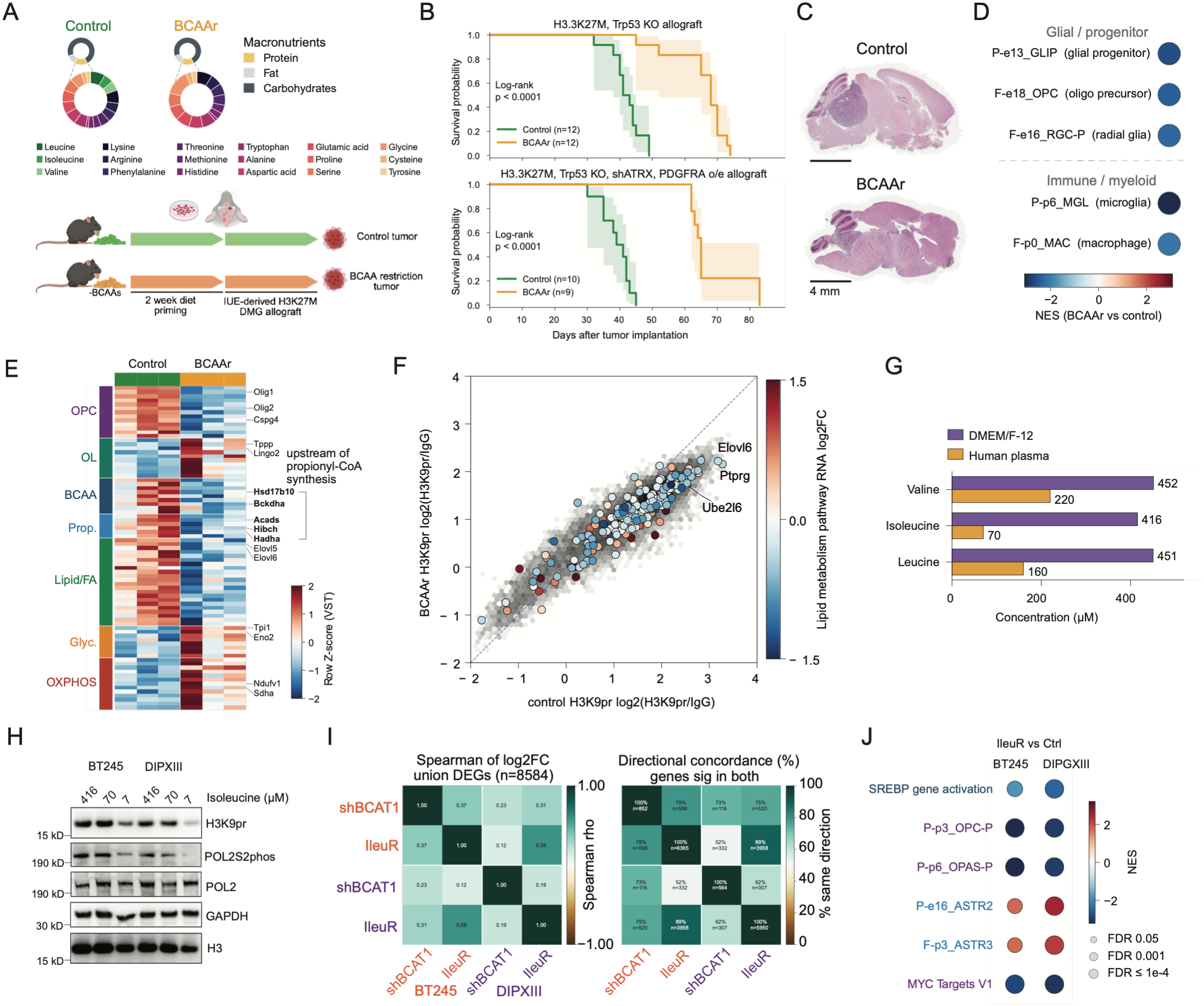
(A) Top: macronutrient and amino acid composition of control and BCAA restricted diets. Bottom: schema of diet priming before engraftment of IUE-derived H3K27M DMG mouse model, maintained on diet until end point lethality and tumor collection. (B) Kaplan-Meier survival of mice bearing 2-hit and 4-hit allograft models on each diet. Shaded bands are 95% confidence intervals and p values by log-rank (Mantel-Cox) test. (C) Mouse brain H&E staining shows engraftment of midbrain-localized tumors in each cohort. (D) Gene set enrichment of BCAAr vs Control diet tumors, most significant mouse braindex signatures from each cell type category (glial/immune) in n=3 independent animals per group, color is NES, size is FDR. (E) Row-z-scored expression (VST) of OPC/OL lineage, BCAA-catabolic, propionyl-CoA handling, lipid, glycolytic and OXPHOS signature genes in control vs BCAAr tumor tissue RNA-seq. n=3 animals per group. (F) Promoter H3K9pr enrichment (log2 H3K9pr/IgG) in BCAAr vs control diet tumors. Gray hexagons are all promoters, colored points are lipid-metabolism genes, colored by matched RNA-seq log2 fold change. (G) BCAA concentrations in DMEM-F12 basal media and human plasma (derived from HPLM commercial composition). (H) Immunoblot of H3K9pr, RNA Pol II Ser2phos and total Polymerase II in 2 lines cultured for 7 days in media formulated with 416, 70 or 7 µM isoleucine. GAPDH and H3, loading controls. Quantification in **Figure S7E**. (I) Left: Spearman correlation of gene-level log2 fold changes across union of differentially expression genes (n=8584) for shBCAT1 and isoleucine restriction (IleuR; 7 µM) in two lines. Right: percentage of genes changing same direction, restricted to genes significant in both comparisons (n annotated per cell). (J) Gene set enrichment for IleuR versus control (416 µM) media culture, pathways concordant in 2 lines; dot color is NES, size is FDR. See also **Figure S7**.

Standard DMEM-F12 contains BCAA concentrations substantially above human plasma (**Figure 7G**). We therefore compared isoleucine at 416 µM, at physiologic 70 µM concentrations and levels restricted to 7 µM. Severe isoleucine restriction reduced H3K9pr and Pol II Ser2 phosphorylation and produced transcriptomic changes concordant with BCAT1 loss, including loss of SREBP-associated lipogenesis, MYC-target and proliferating-OPC programs with relative gain of differentiation-associated signatures (**Figure 7H-J, S7E**). This effect was distinct from general amino-acid-starvation-linked stress response signatures that were not significantly induced (**Figure S7F**). Together, these data establish proof of concept that BCAA availability modulates DMG progression and histone propionylation *in vivo* and show that isoleucine restriction attenuates BCAT1 flux-dependent chromatin states *in vitro*.

## Discussion

Nutrient flux to acetyl-CoA is long recognized to drive transcription via histone acetylation, coupling environmental conditions with cell growth^5,59^. Long-chain histone acyl PTMs (e.g. propionyl, butyryl, crotonyl) were similarly shown to be responsive to acyl-CoA availability. However, their abundance was believed to be much lower than histone acetylation such that a physiological regulatory role was viewed as less plausible^60,61^. Our proteomics discovery of abundant lineage-specific H3K9pr, together with functional studies of its impact on SEC recruitment and transcriptional elongation, reveal that histone propionylation can serve as a major and acetylation-independent mechanism to control gene expression and cell fate in specific contexts. This contributes to the growing view of the nucleus as metabolically active compartment, required to spatially organize chromatin accessibility and gene expression^62,63^. Recently, a nuclear BCAA-catabolic pathway supporting histone propionylation was independently described in pancreatic cancer^64^. The convergence of two unrelated lineages on isoleucine-derived propionyl-CoA argues that this is not restricted to the brain; our data establish H3K9pr to exceed H3K9ac through global, unbiased quantitative mass spectrometry, show it is read by the YEATS–SEC elongation machinery, and that gliomas inherit this state from a normal developmental program rather than acquire it during oncogenic transformation.

Importantly, our data identify that this BCAA-catabolic program of the oligodendroglial lineage is operative during normal development and retained and co-opted in H3K27M-DMG tumors. BCAT1 marks early glial progenitor states, is required for their proliferative programs, and is the pathway node that initiates channeling glioma isoleucine toward elevated propionyl-CoA pools decoupled from TCA cycle oxidation. BCAT1 activity, in turn, sustains non-redundant function of H3K9pr required for ENL recruitment of SEC transcriptional hubs at progenitor and lipogenic genes. This framework is distinct from a model in which H3K27M simply creates a new metabolic pathway; instead, the oncohistone arrests a developmental state in which BCAT1 remains active and essential for maintaining oncogenic potential. The low BCAT1 expression in PFA-EPN, despite shared PRC2 inhibition, further supports lineage context as the determinant of this metabolic state. Our study therefore expands the current framework of cancer metabolism and suggests that tissue lineage-of-origin metabolism can be hijacked by tumor cells to sustain progenitor self-renewal and in turn serve as a therapeutic target.

We show that H3K27M-DMG continually requiring BCAA consumption can be slowed and differentiated by dietary restriction *in vivo*. The pronounced survival benefit of BCAAr in mice with DMG allografts motivates investigation of whether BCAA restriction can be achieved in patients. Beyond acute management of MSUD, a randomized trial deliberately lowered BCAA intake in adults for a four-week double-blind crossover to evaluate benefits in type 2 diabetes. BCAA-free amino acid supplements providing up to 60% of a fixed 1 g/kg/day protein intake could lower postprandial plasma BCAAs by 62% without adverse events^65^. Chronic BCAA restriction is routine in MSUD patients, in which BCAA-free medical food supplies 80-86% of total protein (Abbot Ketonex-2, Mead Johnson BCAD 2, Nutricia MSUD Maxamum)^66^, yet these patients are often supplemented with isoleucine/valine to specifically target leucine restriction^67^. PA/MMA-managing medical practice (isoleucine/valine restricting Abbott Propimex-2, Nutricia XMTVI Asadon) involves careful monitoring of isoleucine levels, as severe depletion carries association with impaired growth^57^. In mice, dual knockout of BCKDH kinase (Bdk) and Gcn2 depletes brain BCAA levels, resulting in oligodendrocyte injury and white matter deficits^68^, resembling our BCAT1-loss phenotype. Overall growth and neurological function will therefore require careful monitoring in children and adult cancer patients subject to BCAAr or focused propionyl-CoA depleting-diets^69^.

In a series of dietary restriction studies in mice, selective removal of components revealed isoleucine withdrawal can account for lifespan extension and improved metabolic health during aging, resembling the restriction of BCAAs, protein or total calories^70–75^. Why isoleucine has distinct effects on aging physiology remains unclear, but our data suggest that altered propionyl-CoA availability and its downstream signaling may contribute to these effects. Consistent with our brain tumor phenotypes, dietary isoleucine restriction impacts fatty acid metabolism of the aged mouse liver^71^ and SREBP2-mediated cholesterol biosynthesis in prostate cancer^76^. Our work here links BCAT1 with a distinctive switch towards propionyl-CoA-supplying flux in the brain, unlike earlier word on pancreatic cancer^64^. Critically, BCAT1 expression is highly cell-type specific in normal tissues, yet numerous disease states display its ectopic presence. Identification of BCAT1-dependent flux towards H3K9pr serves as a foundation to interpret a multitude of diseases wherein BCAT1 contributes to pathophysiology, and where dietary isoleucine levels can drive adverse health outcomes. Compartmentalized BCAA catabolism via an increased ratio of BCAT1 to BCAT2 is associated with EMT states across numerous cancers^77^, which is notable considering strong EMT features in H3K27M-DMGs. *BCAT1* genetic variants are associated with Type 2 Diabetes^78^, and its expression is lost in Parkinson’s disease brain^79^ or abnormally elevated in atherosclerotic plaques^80^ and obese adipose tissue^81^. Together with biochemical evidence that KAT2A/GCN5 can use propionyl-CoA^45,46^, these observations suggest that a BCAT1-histone propionylation axis may be relevant beyond DMG while remaining dependent on lineage and disease context.

A complete picture of why BCAT1 has strong cell type specificity remains to be explored. Our analysis of brain atlases and promoter architecture support a strong connection with Myc, in both normal oligodendroglial progenitors and gliomas amplifying its levels. Notably, Myc transcriptional programs of other cancer models were shown to be dependent on SEC, a complex that is not pan-essential but required in certain anabolic stem cell states^82^. Our model thus positions BCAT1 as downstream of Myc to metabolically supply propionylation at the specific H3K9 residue that supports SEC transcription hub localization via YEATS reader domains. This further helps explain the previously reported sensitivity of H3K27M-DMG to CDK9/SEC inhibition^83^. Tumor progression featuring SEC-ENL recruitment to H3K9pr also suggests therapeutic synergies, such as isoleucine restriction with CDK9 inhibitors, including brain-penetrant Zotiraciclib in clinical use for high-grade glioma treatment (NCT05588141)^84^.

Our model does not discount the possibility that changes to local α-ketoglutarate and glutamate levels also contribute to cell states reliant on BCAT1^35,36,85^, but argues that propionyl-CoA/carnitine in the cytosol and nucleus is a relevant selective outcome. Our structural modeling and comparative genomics reveal that BCAT1 differs from BCAT2 in having an unstructured, less evolutionarily conserved N-terminal tail sequence, which may affect nuclear localization through unknown mechanisms (**Figure S5K-M**). Evolution of human brain development has been marked by a major delay in the rate of myelination compared to other primates, extending glial plasticity in white matter formation until early adulthood^86^. The role here of BCAT1 in tuning progression of OPC differentiation with nutrient status suggests that lineage context shapes windows of human vulnerabilities to brain tumor initiation, alongside therapeutic opportunities. The concordance of developmental, genetic, metabolic, chromatin and survival data identifies BCAA availability as a tractable vulnerability of the H3K27M-maintained glial progenitor state and motivates testing rational combinations with emerging therapies.

## Acknowledgements

B.K. is supported by a ChadTough Defeat DIPG Foundation Fellowship and a CIHR Postdoctoral Fellowship. We thank the McGill Histology Core facility for assistance in tissue analysis. This study used the Molecular Pathology Shared Resource of the Herbert Irving Comprehensive Cancer Center at Columbia University, funded in part through the NIH/NCI Cancer Center Support Grant P30CA013696, and support of the Columbia Stem Cell Initiative Flow Cytometry Core. We thank Brian Strahl and Krzysztof Krajewski for sharing acyl-modified peptides for antibody validation. The Lu lab acknowledges funding from The V Foundation for Cancer Research, Alex’s Lemonade Stand Foundation, and DIPG/DMG Collaborative (The Cure Starts Now Foundation, Brooke Healey Foundation, Melina Michelle Edenfield Foundation, Robert Connor Dawes Foundation, Reflections Of Grace Foundation, The Ayla Foundation, Yuvaan Tiwari Foundation, Aubreigh’s Army Foundation 328, Avery’s Little Army, Whitley’s Wishes, Cure Brain Cancer Foundation, Musella Foundation, Anna’s Bake Sale Foundation, Love4Lucas Foundation, Aidan’s Avengers, Run DIPG, Abbie’s Army, Abby’s Corner Foundation, The Isabella and Marcus Foundation, Lauren’s Fight for Cure, Love, Chloe Foundation, The Gold Hope Project, Nadacni fond Nina). This work was supported by a Large-Scale Applied Research Project grant from Génome Quebec, Genome Canada, the Government of Canada, and Ministère de l’Économie et de l’Innovation du Québec, with the support of the Ontario Research Fund through funding provided by the Government of Ontario to N.J. and C.L.K. Additional funding support was provided by the Canadian Institutes of Health Research (CIHR) grants FDN-154307 and PJT-195865 (to N.J.). N.J. is a member of the Penny Cole Laboratory and holds a Canada Research Chair (CRC) Tier 1 in Pediatric Oncology from CIHR. The Sidoli lab gratefully acknowledges funding from the Aging Biology Foundation, the Hevolution Foundation (AFAR), the ERCM-CFAR Center for AIDS Research, the NIAID for the PROVIDENT grant (1U19AI181977), and the NIH Office of the Director (S10OD030286). J.X. is supported by the National Institutes of Health (NIH) grant R01CA308059 and the American Lebanese Syrian Associated Charities (ALSAC). T.B. research was supported by the AIRC IG 2023-28767 grant. Figures were created in BioRender. Lab, L. (2026) https://BioRender.com/wpmol4w.

## Data availability

All original code has been deposited at GitHub (https://github.com/brianmkrug/BCAT1-propionylation-dec2026) and is publicly available. Any additional information required to reanalyze the data reported in this paper is available from the lead contact upon request.

## Author contributions

B.K., S.A., N.J. and C.L. conceived the study and designed the experiments. T.A.G. designed and performed the in vivo studies, including orthotopic xenograft establishment, survival analyses and dietary branched-chain amino acid restriction experiments. W.J., Z.M., V.S., K.H.G. and X.X. assisted in data generation. A.C. and D.S.K. performed acyl-CoA quantification and stable-isotope tracing by liquid chromatography–mass spectrometry, supervised by N.W.S. S.G. and S.St. performed histone extraction, mass spectrometry acquisition and quantification of histone post-translational modifications, supervised by S.S. R.N. and T.B. provided consultation on histone mass spectrometry analysis. J.W. and J.X. generated and provided *Bcat1*-knockout mouse tissue. C.R., D.F. and N.Ju. managed mouse experiments and data generation. M.D.T. provided patient tumor and normal brain metabolomics data. R.L.G. and A.F.A. performed computational analyses of metabolomic, transcriptomic, single-cell and epigenomic datasets, with input from C.L.K. B.K., S.A., N.J. and C.L. wrote the manuscript. All other authors contributed experiments, data analysis, and reviewed and edited the manuscript. S.A., N.J. and C.L. supervised the study and acquired funding.

## Declaration of generative AI and AI-assisted technologies in the manuscript preparation process

During the preparation of this work, the authors used Claude AI models for data processing, code assembly and text review. The authors reviewed and edited the output as needed and take full responsibility for the content of the published article.

---

**Figure S1. related to Figure 1.**
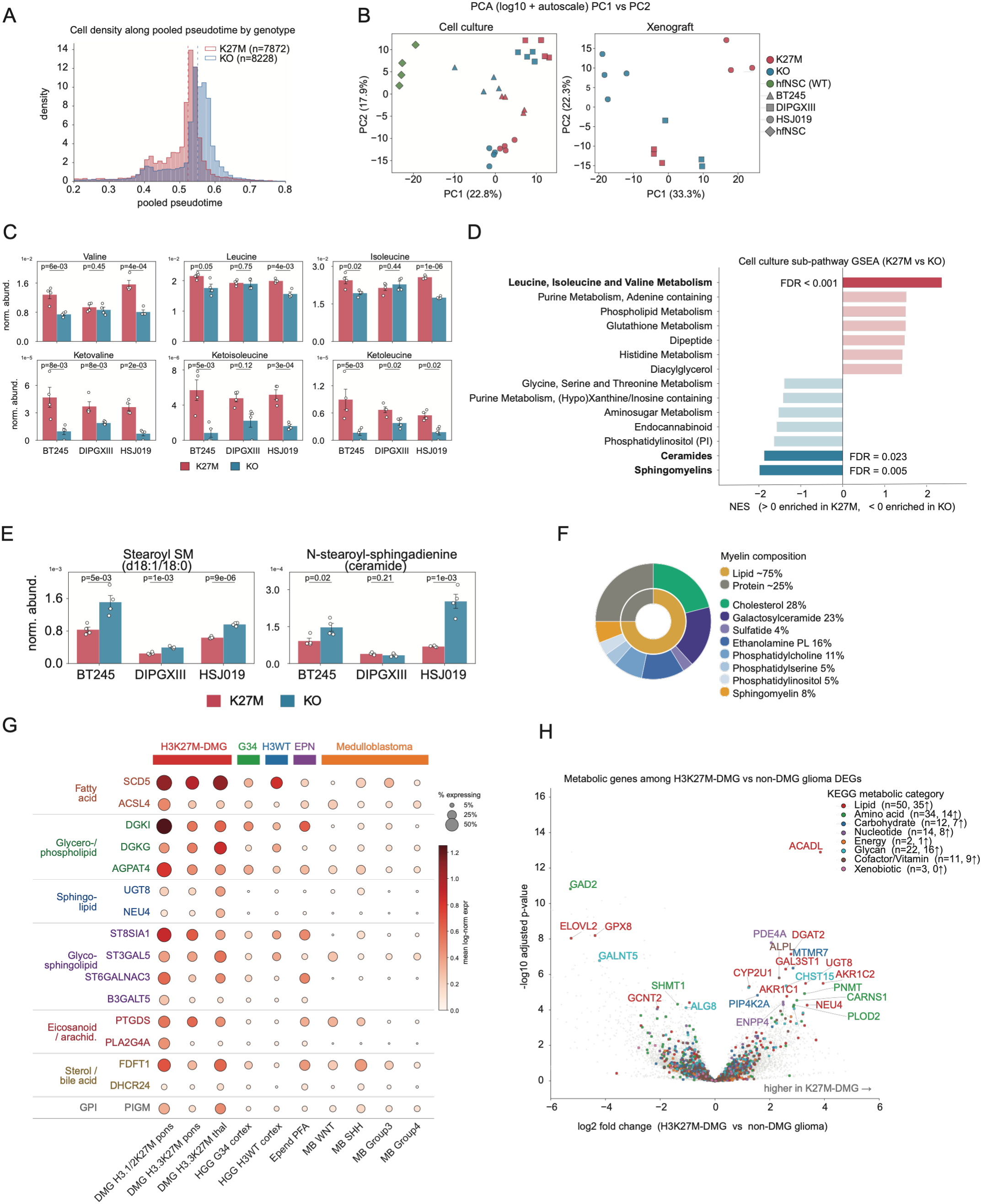
(A) Distribution of xenograft tumor cells along pooled pseudotime trajectory, depicted in Figure 1A showing compositional early bias in K27M compared to KO, consistent with differentiation blockade. (B) Principle-component analysis of cell culture (left, n=28 samples) and xenograft (right, n=14 samples) metabolomes, on log10-transformed autoscaled abundances. Color is genotype, shape is cell line of origin. Percentage variance explained is given on each axis. (C) Cell culture abundances of 3 BCAAs (top) and their respective BCKAs (bottom) across lines and genotypes. Bars are mean ± SEM with individual replicates overlaid; n=4 per group. (D) Metabolite-set enrichment analysis across Metabolon sub-pathways in cell culture, K27M vs KO. FDR is listed for sets FDR<0.05 (Benjamini-Hochberg). (E) Cell culture abundances of lipids in three isogenic pairs. Bars are mean ±SEM for n=4 replicates per group. (F) Composition of CNS myelin by dry weight (outer ring: lipid vs protein, inner ring: lipid classes), redrawn from published values. (G) Mean log-normalized expression of lipid metabolism genes across malignant cells from pediatric brain tumor entities (Jessa et al., 2022; GEO GSE210567 and Riemondy et al., 2022; GEO GSE155446). Dot color is mean expression, dot size is the percentage of cells expressing the gene. Genes are grouped by lipid class; columns are grouped by tumor subgroup. (H) Volcano plot of metabolic genes differentially expressed between H3K27M-DMG and non-DMG glioma pseudobulk. Points are colored by KEGG metabolic category, with the number of significant genes and the number up in K27M-DMG given in the key.

**Figure S2. related to Figure 2.**
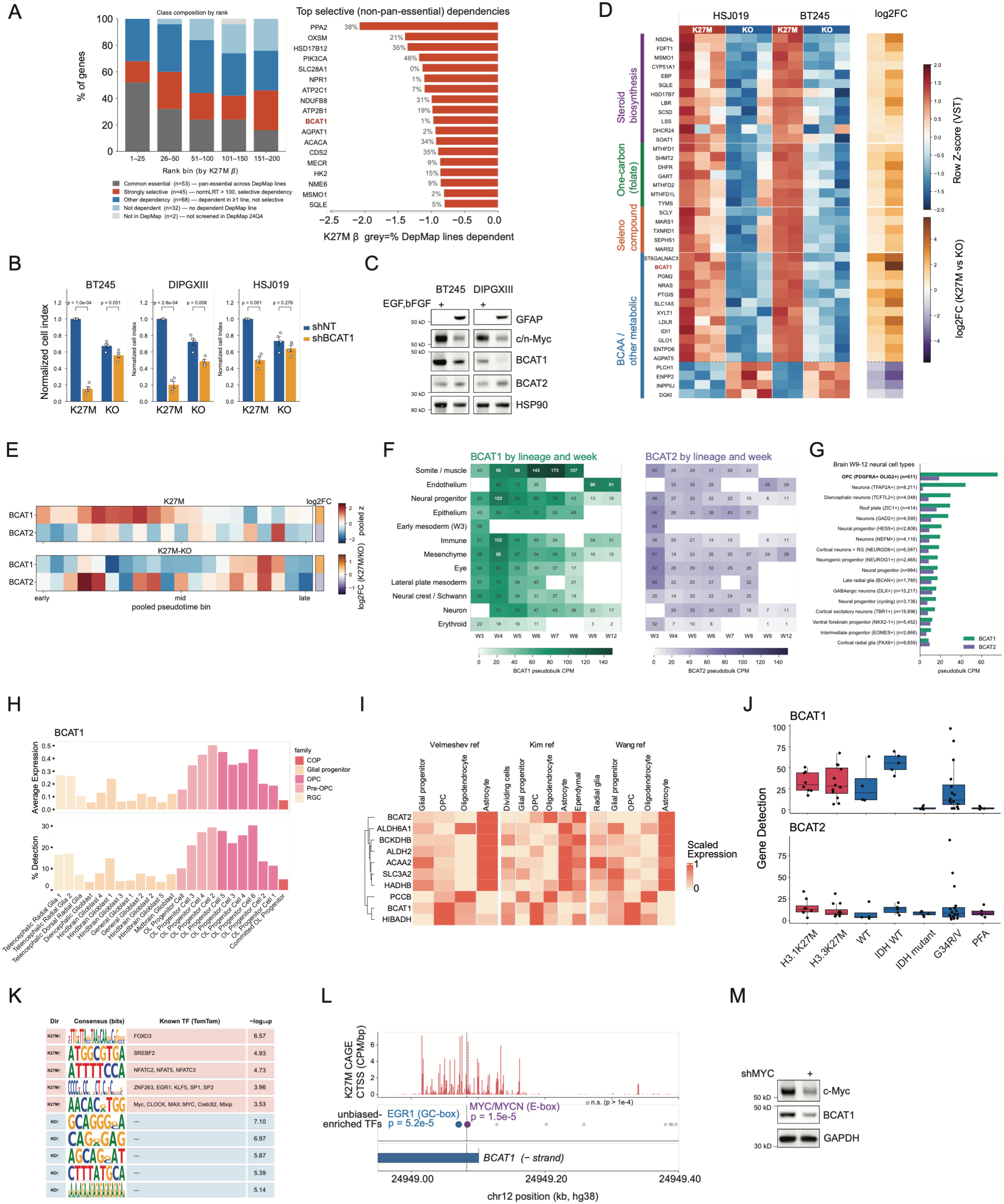
(A) Left: DepMap dependency class composition of the top 200 K27M-preferential screen hits, binned by rank. Right: the most selective (non-pan-essential) dependencies among them, ordered by K27M beta; the gray number on each bar is the percentage of DepMap lines dependent on that gene. BCAT1 is highlighted. DepMap release 24Q4. (B) Clonogenic growth of 3 lines K27M/KO cells expressing shNT or shBCAT1, normalized within each line to shNT. Bars are mean ± SEM with individual experiments overlaid; n=4 independent experiments. p values by paired two-tailed t-test. (C) Immunoblots for GFAP, c-Myc/n-Myc, BCAT1 and BCAT2 in 2 lines cultured with or without EGF and bFGF stem cell factors. HSP90, loading control. (D) Row-z-scored expression (VST) of steroid-biosynthesis, one-carbon/folate, selenocompound and BCAA/other metabolic genes in HSJ019 and BT245 K27M and KO xenografts, with the corresponding log2 fold change (K27M vs KO) shown at right. BCAT1 is highlighted. (E) Z score expression changes across pooled pseudotime bins of HSJ019 K27M and KO xenograft tumor cells, alongside log2FC Source data: Krug et al., 2026 GEO GSE205249. (F) Heatmaps of BCAT1 (left) and BCAT2 (right) pseudobulk CPM for each lineage (rows) at each post-conceptional week (columns). W3–W8 are whole-body or whole-head dissections, and W9–W12 are brain-only dissections. Both heatmaps share one color scale (0–150 CPM) and the numbers in each cell are the CPM values. Blank cells have fewer than 50 cells. BCAT1 is expressed broadly and generally exceeds BCAT2 from W4 onward, whereas BCAT2 stays low and relatively uniform. (G) BCAT1 (green) and BCAT2 (purple) pseudobulk CPM in neural cell types from W9–W12 brain samples (cell types with ≥300 cells; n per type in parentheses). The number beside each pair is the BCAT1/BCAT2 ratio. OPCs (PDGFRA+ OLIG2+; n=511) have the highest BCAT1 of any neural cell type (76 CPM vs 8–44 CPM). (H) BCAT1 average expression (top) and percentage of cells detected (bottom) across fine-grained radial-glial, glial-progenitor, pre-OPC, OPC and COP populations of the human developing brain. Source data from Mannens et al. (I) Scaled expression of BCAA-catabolic and downstream-oxidation enzymes across cell types in three independent human brain single-cell references (Velmeshev, Kim, Wang). Rows are hierarchically clustered. (J) BCAT1 (top) and BCAT2 (bottom) gene detection across glioma subgroups. Boxes show median and interquartile range; each point is one tumor. (K) *De novo* motifs enriched in CAGE-defined promoters that are differentially used in K27M (red) versus KO (blue) DIPGXIII, with the closest known TF match (TomTom, where identified) and −log10 q. (L) CAGE CTS signal (CPM/bp) at the BCAT1 locus in K27M cells, with the positions of unbiased enriched motifs indicated below. Gray points, non-significant motif positions. Coordinates are hg38. (M) Immunoblot for c-Myc and BCAT1 following MYC knockdown (BT245). GAPDH, loading control. Representative of n=2 independent experiments.

**Figure S3. related to Figure 3.**
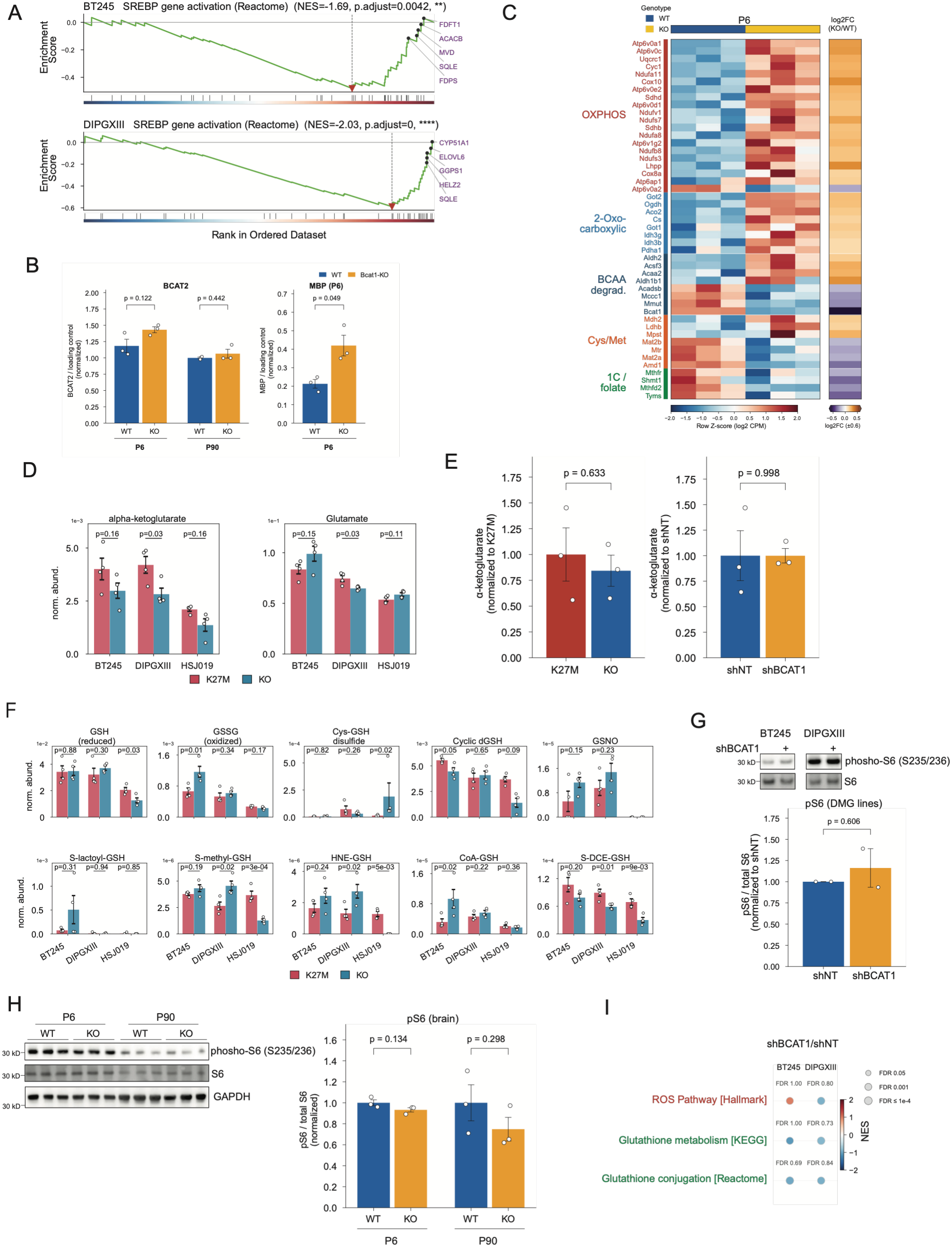
(A) GSEA running-enrichment plots for the Reactome SREBP gene-activation set in shBCAT1 versus shNT RNA-seq, in BT245 (top; NES = −1.69, p-adj = 0.0042) and DIPGXIII (bottom; NES = −2.03, p-adj < 0.0001). Leading-edge genes are labeled. (B) Quantification of BCAT2 (left, P6 and P90) and MBP (right, P6) immunoblot signal in WT and *Bcat1*-KO mouse brain, normalized to loading control. Bars are mean ± SEM with individual mice overlaid; n=3 mice per group. p values by Welch’s unpaired two-tailed t-test. (C) Heatmap representation of differentially expressed metabolic genes from WT vs *Bcat1*-KO mouse brain at P6, from pathway signatures altered at this stage. Log2-CPM and log2FC are represented for each gene in n=3 animal replicates. (D) Cell-culture abundances of α-ketoglutarate and glutamate in BT245, DIPGXIII and HSJ019 K27M and KO cells. Bars are mean ± SEM with individual replicates overlaid. (E) Enzymatic α-ketoglutarate assay (abcam, see Methods) in K27M versus KO cells (left) and in shNT versus shBCAT1 cells (right), normalized to control. Bars are mean ± SEM with individual experiments overlaid; n=3 per group. p values by Welch’s unpaired two-tailed t-test. (F) Cell-culture abundances of ten glutathione-pathway species in the three isogenic pairs. Bars are mean ± SEM with individual replicates overlaid; n=4 replicates per group. (G) Immunoblot for phospho-S6 (S235/236) and total S6 in BT245 and DIPGXIII ± shBCAT1, with quantification at right. Bars are mean ± SEM; n=2 lines, 1 blot each; p value by ratio-paired one-sample t-test of shBCAT1/shNT against 1. (H) Immunoblot for phospho-S6 (S235/236), total S6 and GAPDH in WT and Bcat1-KO mouse brain at P6 and P90, with quantification at right. Bars are mean ± SEM with individual mice overlaid; n=3 mice per group. p values by Welch’s unpaired two-tailed t-test. (I) Gene-set enrichment for ROS and glutathione gene sets in shBCAT1 versus shNT RNA-seq, in BT245 and DIPGXIII. Dot color is NES, dot size is FDR; no set reaches FDR < 0.05. Statistics: (C, E) Welch’s unequal-variance two-tailed t-test on log10 abundances, unadjusted. See also Figure 3.

**Figure S4. related to Figure 4.**
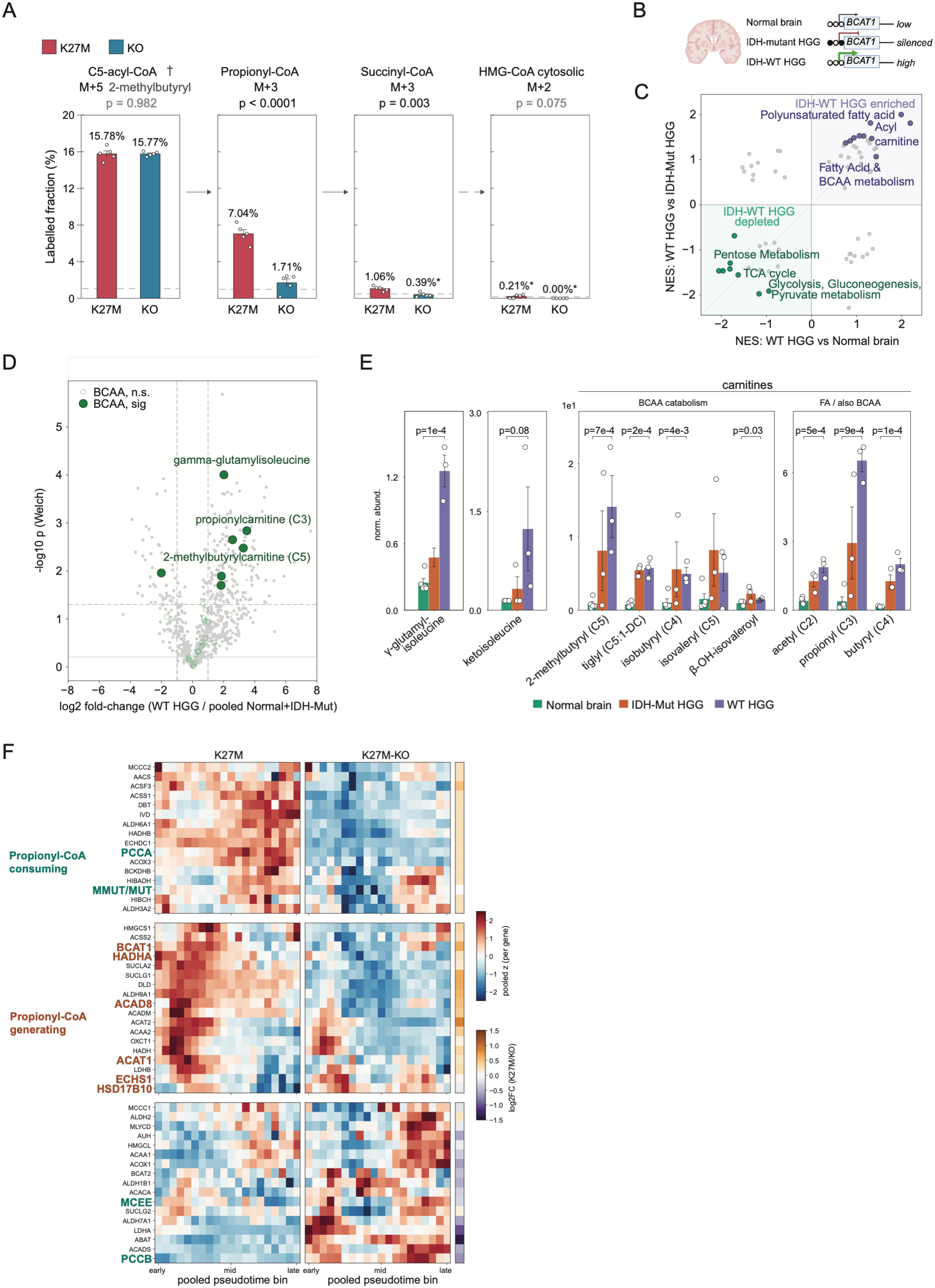
(A) Extent of isoleucine labeling in its branch of acyl-CoAs in K27M and KO cells (DIPGXIII) cultured in human plasma like medium (HPLM). Bars are mean ± SEM with individual replicates overlaid; n=5 replicates. (B) Schematic of BCAT1 promoter expression in normal brain, IDH-mutant and IDH-WT HGG. (C) Sub-pathway metabolite set enrichment plotted as NES comparing IDH-WT HGG versus normal brain x and versus IDH-mutant HGG (y). Pathways enriched in both are colored purple, and depleted in both green. (D) Volcano plot of tissue metabolites in IDH-WT HGG versus pooled normal brain and IDH-mutant HGG. dashed lines mark p=0.05 and log2FC=±1. (E) Tissue abundances of γ-glutamylisoleucine, ketoisoleucine, BCAA-derived acylcarnitines and fatty-acid acylcarnitines across normal brain (n=5), IDH-mutant HGG (n=3) and IDH-WT (n=3) HGG. Bars are mean ± SEM with individual patients overlaid. (F) Per-gene pooled z-scored expression of BCAA-catabolism genes across pooled pseudotime in HSJ019 K27M versus K27M-KO, similarity-clustered into three blocks, showing coordinated enrichment of expression of BCAT1 and propionyl-CoA synthesizing enzymes (brown), unlike propionyl-CoA consuming enzymes (green), with the pseudobulk log2FC strip alongside.

**Figure S5. related to Figure 5.**
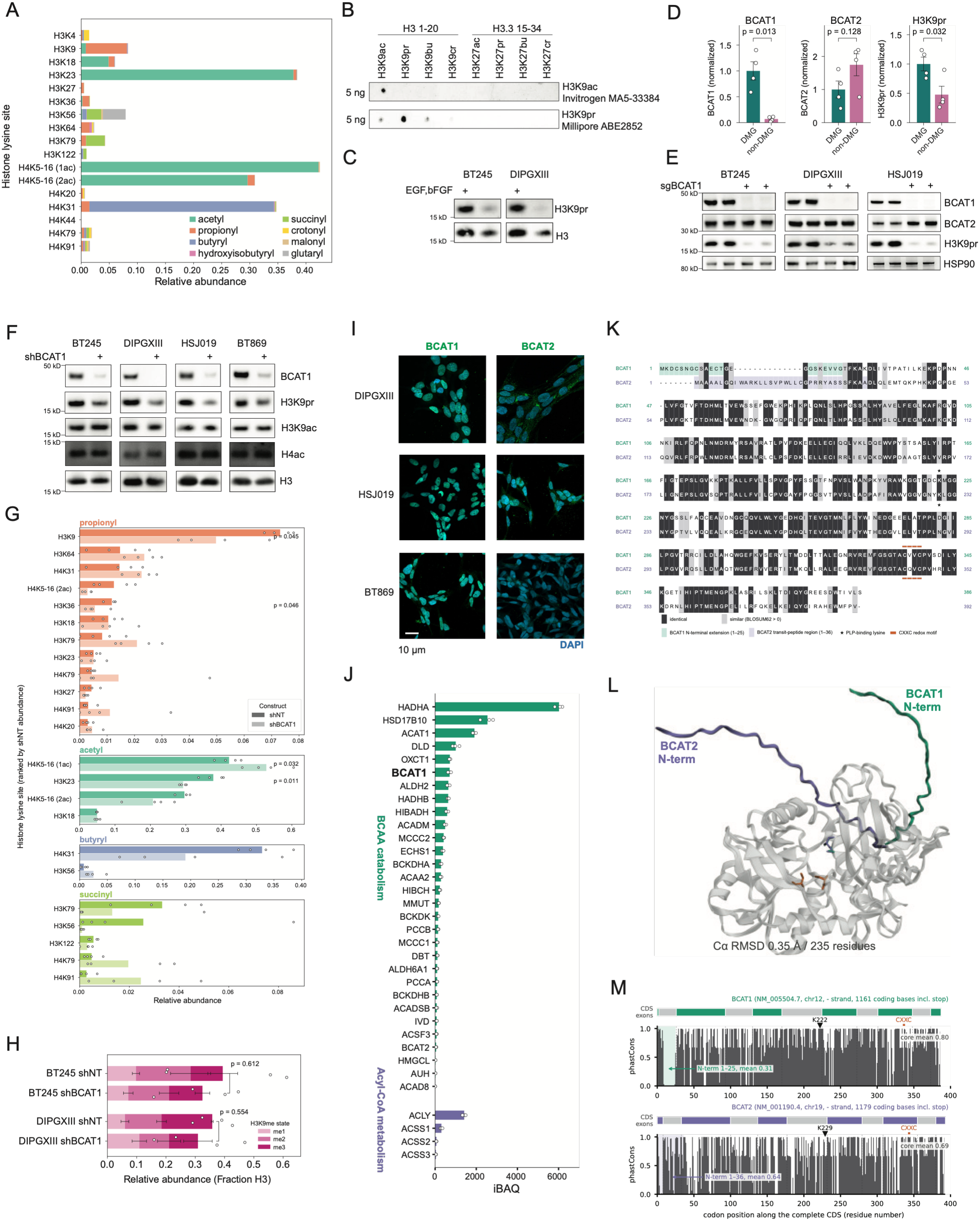
(A) Acyl PTM quantification across regulatory lysine sites in DIPGXIII, representing mean of n=4 replicates. (B) Dot blot of the H3K9ac (Invitrogen MA5-33384) and H3K9pr (Millipore ABE2852) antibodies against 5 ng of H3 1–20 and H3.3 15–34 peptides bearing acetyl, propionyl, butyryl or crotonyl modifications at K9 or K27. (C) Immunoblot for H3K9pr and H3 loading control in BT245 and DIPGXIII cultured with or without EGF/bFGF. (D) Quantification of BCAT1, BCAT2 and H3K9pr immunoblot signal in DMG versus non-DMG cell lines, normalized to the DMG mean. Bars are mean ± SEM with individual lines overlaid; n=4 cell lines per group. p values by Welch’s unpaired two-tailed t-test. (E) Immunoblot for BCAT1, BCAT2 and H3K9pr in BT245, DIPGXIII and HSJ019 ± sgBCAT1 (two independent clones). HSP90, loading control. (F) Immunoblot for BCAT1, H3K9pr, H3K9ac, H4ac and total H3 in four DMG lines ± shBCAT1, showing that BCAT1 loss reduces H3K9pr without a matched loss of H3K9ac or H4ac. (G) Abundant acyl PTMs from DIPGXIII cell line upon BCAT1 knockdown, bars represent mean of n=4 replicates and error bars ±SEM. p values by Welch’s unpaired two-tailed t-test. (H) Stacked bar plots of H3K9 methylation states in control shNT and shBCAT1 lines, bars representing mean abundances ±SEM. p values by Welch’s unpaired two-tailed t-test. (I) BCAT1 (left) and BCAT2 (right) immunofluorescence in DIPGXIII, HSJ019 and BT869. DAPI, blue. Scale bar, 10 µm. Representative images of n=2 independent experiments. (J) Protein abundance (iBAQ) values of BCAA-catabolic (green) and acyl-CoA-metabolic (purple) enzymes in DIPGXIII cells, by quantitative proteomics. Bars are mean with individual replicates overlaid; n=3. (K) Global pairwise alignment of human BCAT1 (UniProt P54687, 386 aa) and BCAT2 (O15382, 392 aa), BCAT1 as reference. Needleman–Wunsch with BLOSUM62, gap open −11 / extend −1 and free end gaps: 217 of 377 aligned positions are identical (57.6%), 73.7% similar. Dark boxes, identical residues; light boxes, similar (BLOSUM62 > 0). Tinted residues mark the BCAT1 N-terminal extension (1–25) and the BCAT2 transit-peptide region (1–36); neither has a counterpart in the other paralogue, and windowed identity does not exceed 40% until alignment column 57. (L) AlphaFold DB models AF-P54687-F1 and AF-O15382-F1 (v6) superimposed on structurally equivalent Cα atoms (iterative outlier removal): RMSD 0.35 Å over 235 residues. Folded cores, gray; BCAT1 1–25, green; BCAT2 1–30, purple. Both N-terminal tails are low-confidence predictions (pLDDT < 70) and are called intrinsically disordered (metapredict V3: BCAT1 1–25, BCAT2 1–36). (M) phastCons conservation (UCSC hg38, 100-way vertebrate alignment) across the complete coding sequence of each gene, shown as the per-codon mean of the three base scores against residue number. Dashed lines and the block track give CDS exon boundaries; shading marks the divergent N-terminal region. Mean phastCons in the N-terminal region versus the folded core is 0.31 vs 0.80 for BCAT1 and 0.64 vs 0.69 for BCAT2; the corresponding phyloP difference is significant for both (Mann–Whitney p = 1.3× 10⁻¹¹ and 3.6 × 10⁻⁶). Spliced CDS translates exactly to the UniProt canonical sequence for both transcripts; phastCons covers 100% of coding bases.

**Figure S6. related to Figure 6.**
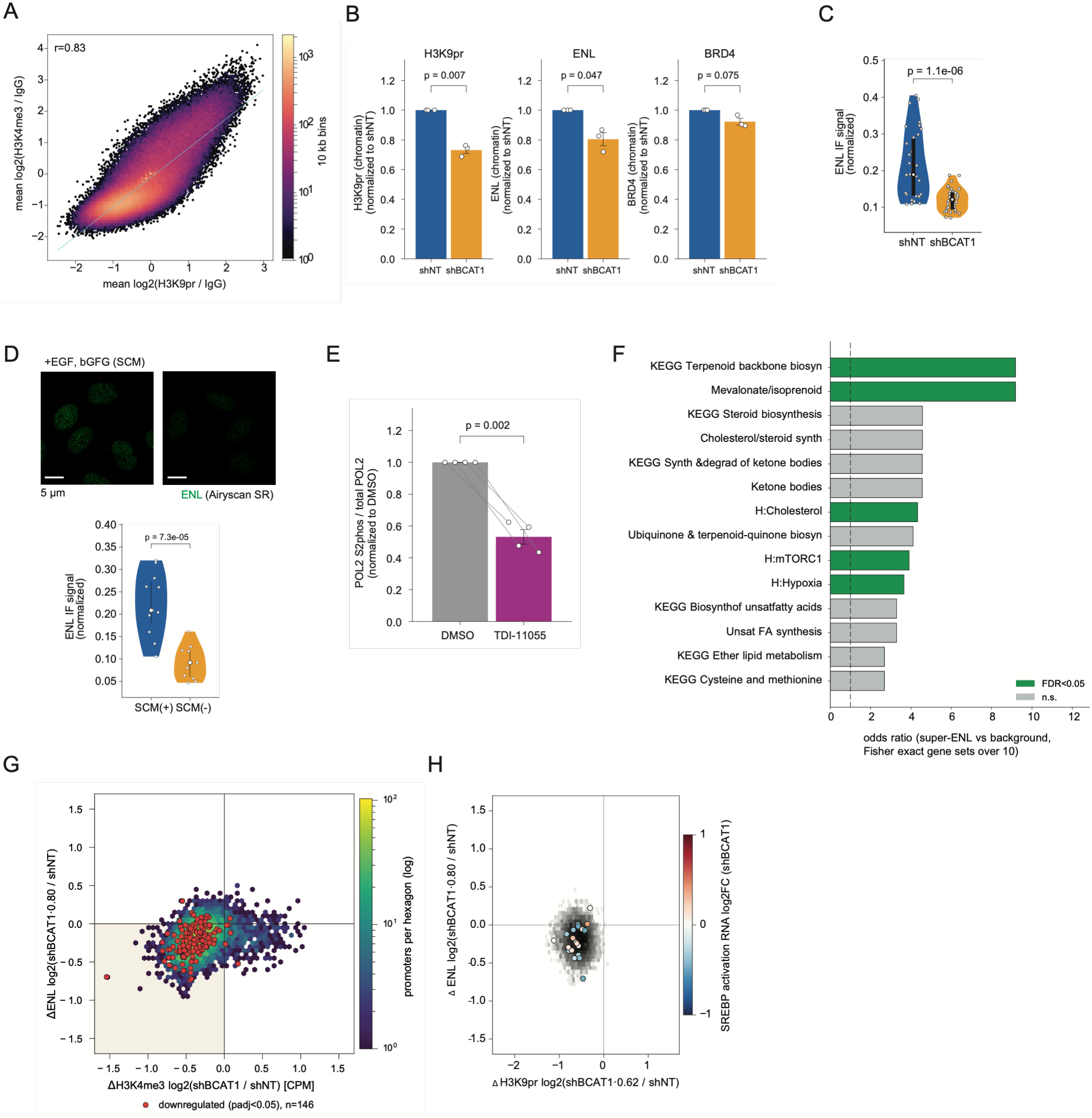
(A) Density scatter of mean log2(H3K4me3/IgG) against mean log2(H3K9pr/IgG) in 10-kb bins. Color is bin count; Pearson r = 0.83. (B) Quantification of chromatin-fraction immunoblot signal for H3K9pr, ENL and BRD4 in shBCAT1 relative to shNT. Bars are mean ± SEM with individual replicates overlaid; n=3 replicates. p values by ratio-paired one-sample t-test against 1. (C) ENL immunofluorescence signal per nucleus in shNT versus shBCAT1 cells. Violins show the full distribution with individual nuclei overlaid; white point, median; box, interquartile range. p = 1.1 × 10⁻⁶ by Welch’s unpaired two-tailed t-test. (D) ENL immunofluorescence (Airyscan super-resolution) in cells cultured with and without EGF/bFGF (SCM), with quantification below. Scale bars, 5 µm. p = 7.3 × 10⁻⁵ by Welch’s unpaired two-tailed t-test. (E) RNA Pol II Ser2-phosphate signal normalized to total POL2, in DMSO versus TDI-11055. Bars are mean ± SEM with paired replicates connected; n=4 blots (2 cell lines × 2 replicates). p = 0.002 by paired two-tailed t-test. (F) Enrichment of metabolic and Hallmark gene sets among super-ENL promoters relative to all promoters. Bars are odds ratios from a two-sided Fisher exact test on gene sets with more than ten members; green, FDR < 0.05. The dashed line marks an odds ratio of 1. (G) Change in promoter ENL against change in promoter H3K4me3 on BCAT1 knockdown (log2 shBCAT1/shNT). Color is promoter density per hexagon; red points are the 146 genes significantly downregulated in matched RNA-seq (p-adj < 0.05). (H) Change in promoter ENL against change in promoter H3K9pr on BCAT1 knockdown, with SREBP-activation genes overlaid and colored by their RNA log2 fold change.

**Figure S7. related to Figure 7.**
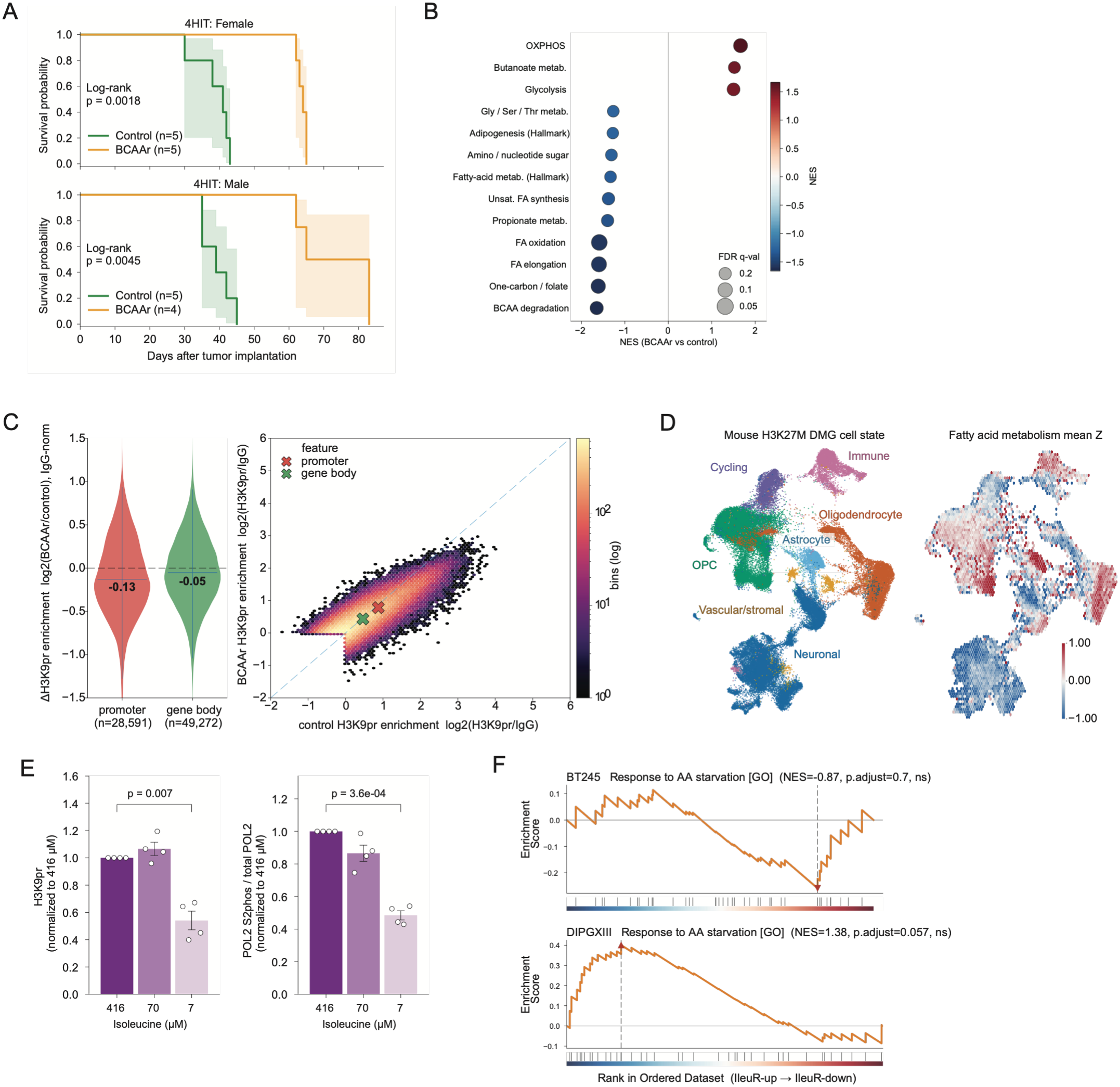
(A) Kaplan–Meier survival of female (top) and male (bottom) mice bearing H3.3K27M allografts on control versus BCAAr diet. Shaded bands are 95% confidence intervals; group sizes are given in the panel. p values by log-rank (Mantel–Cox) test. (B) Gene-set enrichment for BCAAr versus control tumors. Dot color is NES, dot size is FDR q value. (C) Left: change in H3K9pr enrichment (log2 BCAAr/control, IgG-normalized) at promoters (n=28,591) and gene bodies (n=49,272); violins show the full distribution with the median annotated. Right: BCAAr against control H3K9pr enrichment across all bins, with the promoter (red) and gene-body (green) medians marked; the dashed line is y = x. (D) UMAP of single cell profiles from mouse DMG allograft model by cell identity (left) and mean z-scored fatty acid metabolism expression score (right). Data from McNicholas et al. (2023). (E) H3K9pr (left) and RNA Pol II Ser2-phosphate normalized to total POL2 (right) in cells cultured at 416, 70 or 7 µM isoleucine, normalized to 416 µM. Bars are mean ± SEM with individual blots overlaid; n=4 blots (2 cell lines × 2 replicates). p values compare 416 µM with 7 µM by paired two-tailed t-test. (F) GSEA running-enrichment plots for the GO "response to amino acid starvation" set in the IleuR-versus-control ranked gene list, in BT245 (top; NES = −0.87, p-adj = 0.7) and DIPGXIII (bottom; NES = 1.38, p-adj = 0.057).

## Methods

### Approval and consent

This research was approved by the Institutional Review Boards of the respective institutions from which samples were collected, including the Research Ethics and Review Board of McGill University and Affiliated Hospitals Research Institutes. Experiments with mice were performed in accordance with protocols approved by the McGill University Health Centre (RI-MUHC) Animal Care Committee and in compliance with the Canadian Council on Animal Care (CCAC) guidelines. Mice were housed under cycles of 14-h light and 10-h dark at room temperature monitored by building automation in the range of 20-26°C and relative humidity between 40-60%. All animal studies completed at the University of Pittsburgh were carried out in an ethical manner according to protocols approved by the University of Pittsburgh Institutional Animal Care and Use Committee (IACUC) (26058336, PI: Agnihotri).

### Cell culture

Tumor-derived cell lines were maintained in DMEM-F12 (Invitrogen) supplemented with SM1-vitamin A (StemCell Technologies, 1x), N-2 supplement (Gibco, 1x), bFGF (StemCell Technologies, 10 ng/mL), rhEGF (StemCell Technologies, 20 ng/mL), and heparin (StemCell Technologies, 0.0002%) on plates coated in Matrigel (Corning, 100x dilution). DMEM-F12 was reconstituted from powder (USBiological Life Sciences) and amino acids (Sigma) for restriction experiments. For the isoleucine-restriction experiments profiled by RNA-seq, media were reconstituted with 7 µM isoleucine and standard levels of all other amino acids. All lines tested negative for mycoplasma contamination, checked monthly using the MycoAlert Mycoplasma Detection Kit (Lonza). Tumor-derived cell lines were confirmed to match original samples by STR fingerprinting. Parental DIPGXIII and BT245 were respectively obtained from the Monje and Ligon labs, HSJ019 was derived from a patient sample in the Jabado lab. TDI-11055 (MedChemExpress) was dissolved in DMSO and applied to cell culture for 48 hours at a dose of 20 µM. Isotope-labeled amino acids were purchased from Cambridge Isotope Laboratories: L-Leucine (CNLM-281; ¹³C₆, 99%; ¹⁵N, 99%), L-Isoleucine (CLM-2248; ¹³C₆, 99%) and L-Valine (CNLM-442; ¹³C₅, 99%; ¹⁵N, 99%), dissolved in water and added to complete cell culture media at a 1:1 molar ratio with the unlabeled amino acid already present in the medium, 24 hours prior to cell collection by scraping in cold 10% TCA and flash freezing. For the tracing experiment shown in **Figure S4A**, cells were transferred to human plasma-like medium (HPLM; ThermoFisher) 7 days before tracer addition and labeled under the same conditions. For BCAT1 knockdown, lentivirus was produced carrying inducible shRNAs (SMARTvector Human Inducible Lentiviral shRNA, piSMART hEF1a/TurboGFP backbone) targeting BCAT1 (V3SH11252-228293313, V3SH11252-226214643 and V3SH11252-226210815), alongside a parallel non-targeting control (shNT) vector. Knockdown was induced with doxycycline at 200 ng/mL in the culture media, replenished every 2 days. For MYC knockdown, Lenti-sh1368 knockdown c-myc was a gift from Robert N. Eisenman (Addgene plasmid #29435; http://n2t.net/addgene:29435; RRID:Addgene_29435)^1^.

### Metabolomics

Global untargeted metabolomic profiling was performed by Metabolon, Inc. using an established UPLC-MS/MS framework for broad small-molecule detection and relative quantification^2^. Comparable Metabolon-based workflows have been used in prior brain tumor metabolomic studies, including posterior fossa ependymoma and glioma analyses^3,4^. Each tissue specimen was supplemented with recovery standards before extraction to provide technical controls for sample processing and downstream analytical performance. Proteins were precipitated with methanol under vigorous agitation, and insoluble material was removed by centrifugation. The clarified metabolite extract was then divided into five portions. Four portions were assigned to complementary UPLC-MS/MS conditions: two reverse-phase positive-ion electrospray ionization (ESI) methods optimized separately for relatively hydrophilic and hydrophobic metabolites, one reverse-phase negative-ion ESI method, and one hydrophilic interaction chromatography (HILIC) negative-ion ESI method. The fifth portion was retained as backup material. Organic solvent was removed using a TurboVap system, and the dried extracts were maintained under an inert nitrogen atmosphere overnight before mass spectrometric analysis. Before injection, each fraction was reconstituted in a solvent formulation appropriate for its assigned UPLC-MS/MS method. Fixed-concentration internal standards were included in each preparation to monitor injection and chromatographic consistency. Analyses were carried out on a Waters ACQUITY UPLC system coupled to a Thermo Scientific Q-Exactive high-resolution mass spectrometer equipped with a heated electrospray ionization (HESI-II) source and an Orbitrap analyzer operated at 35,000 resolution. Reverse-phase separations used a Waters BEH C18 column with gradients of water, methanol, and acetonitrile containing 0.05% perfluoropentanoic acid and 0.1% formic acid. HILIC separation was performed on a BEH Amide column using water/acetonitrile with 10 mM ammonium formate at pH 10.8. Data acquisition alternated between full-scan MS and data-dependent MS^n scans over 70-1000 m/z, with dynamic exclusion used to increase metabolite coverage. Metabolite identities were assigned by matching chromatographic retention behavior, accurate mass, and MS/MS fragmentation data against Metabolon’s spectral reference library. Relative abundance was calculated from integrated peak areas and normalized to the mass of tissue analyzed. Missing measurements were imputed using the minimum observed value. Analytical quality was monitored with pooled technical replicates, blanks, and internal standards included throughout the run. Experimental specimens were analyzed in randomized order with quality-control injections interspersed across the sequence, and relative standard deviations were used to track instrument performance and overall reproducibility.

For all analyses, abundances were log10-transformed to stabilize variance and symmetrize fold-changes. For unsupervised analyses, log10 abundances were auto-scaled per metabolite (mean-centered, unit variance). Principal component analysis was computed with scikit-learn^5^, and hierarchical clustering used Ward linkage on Euclidean distances^6^ (SciPy^7^); for the integrated heatmap, metabolites were additionally z-scored within each dataset to remove the between-dataset offset. Differential abundance between genotypes was tested within each cell line using two-sided Welch (unequal-variance) t-tests on log10 abundances, with log2 fold-changes computed as the difference of group mean log10 values divided by log10(2). P-values were corrected within each line by the Benjamini-Hochberg false-discovery-rate (FDR) procedure; metabolites with FDR < 0.05 and |log2 fold-change| > 1 were called significant. Bar plots report group mean ± SEM with individual values overlaid and the corresponding per-comparison Welch t-test p-value. To estimate the shared genotype effect across lines, a per-metabolite ordinary-least-squares model (log10 abundance ∼ genotype + cell line) was fitted (statsmodels^8^), and its genotype t-statistic was used to rank metabolites for pre-ranked gene-set enrichment analysis^9^ of Metabolon sub- and super-pathways with GSEApy (v1.3.0; 2000 permutations, minimum set size 3)^10^, reporting normalized enrichment scores with BH-FDR. Because sample sizes are small, tests are per-line (with line-specific FDR denominators), and low-abundance metabolites are affected by imputation, results are exploratory and effects reproduced across datasets are weighted most. Analyses used Python 3.10 with NumPy^11^ and pandas^12^; figures used Matplotlib^13^. Alpha-ketoglutarate in cell cultures was measured in 96 well plate format using the Abcam kit ab83431, based on optical density 570 nm and normalized to protein concentration determined by Bradford reagent.

### CRISPR screen

The library was obtained from Addgene #110066^14^, validated for coverage by sequencing, and delivered to DIPGXIII K27M and K27M-KO lines at a multiplicity of infection of 0.5, and selected with 2 µg/mL puromycin. Approximately 1.5×10^7^ cells were maintained post-selection and passaged to maintain library representation at 500x. Genomic DNA was extracted from ∼3.0×10^7^ cells at passage zero (P0) and after 28 days (four passages). Libraries were created using custom primer amplification and sequencing (100M reads/library). MAGeCK-MLE^15^ was used for analysis to derive gene-level beta scores from initial and final passage comparison.

### *Bcat1* knockout mouse analysis

C57BL/6 mice and constitutive *Bcat1* knockout mice^16^ were maintained in the Animal Resource Center at St. Jude Children’s Research Hospital under a 12-h light/12-h dark cycle at 24°C. All animal protocols were approved by the Institutional Animal Care and Use Committee (IACUC) at SJCRH. Breeding cages for C57BL/6 and *Bcat1* knockout mice were established concurrently. Offspring generated from these breeding cages were euthanized at postnatal day 6 (P6) by decapitation, whereas adult mice were euthanized at 3 months of age (P90) by cervical dislocation. Both male and female mice were used. Brains were immediately removed and transferred to a dish containing ice-cold PBS. Surrounding non-brain tissues were carefully removed to obtain intact brain specimens. The brain hemispheres were separated along the midline. One hemisphere was immediately flash-frozen in liquid nitrogen and stored at −80°C for subsequent analyses. The contralateral hemisphere was fixed in 10% neutral-buffered formalin for 24 h at room temperature and subsequently transferred to 70% ethanol for long-term storage at 4°C.

### Tissue histology

Sections 4 µm thick were deparaffinized and rehydrated. The IHC was performed with the Discovery Ultra instrument from Roche. For dual IHC, after antigen retrieval treatment (Citrate buffer, 32 min), sections were incubated for 32 min at 37 °C with anti-H3K27M (RevMab RM192, 1:600) followed by secondary Ab incubation with OmniMap anti-Rb HRP (760-4311, Roche) for 20 min at room temperature, followed by the Discovery Purple detection kit (760-229). After antibody denaturation, sections were incubated for 32 min at 37 °C with anti-BCAT1 (CST 88785, 1:50) followed by secondary Ab incubation with OmniMap anti-Rb HRP (760-4311, Roche) for 20 min at room temperature, followed by the Discovery Teal detection kit (760-247, Roche). Slides were then counterstained with hematoxylin, dehydrated, cleared and mounted with a cover slip. For the single IHC protocol, after antigen retrieval treatment (Citrate buffer, 32 min), sections were incubated for 32 min at 37 °C with anti-H3K9pr (Millipore ABE2852, 1:100) followed by secondary Ab incubation with OmniMap anti-Rb HRP (760-4311, Roche) for 20 min at room temperature, followed by the ChromoMap DAB detection kit (760-159, Roche). Slides were then counterstained with hematoxylin, dehydrated, cleared and mounted with a cover slip. Luxol Fast Blue (LFB) staining protocol utilized tissue sections deparaffinized and hydrated in distilled water. Slides were incubated in Luxol Fast Blue solution overnight at room temperature, rinsed in distilled water, dipped in lithium carbonate solution, rinsed, incubated in cresyl echt violet for 2 minutes, rinsed, dehydrated in absolute alcohol, cleared and mounted. For all slide analysis, slides were digitally scanned using an Aperio Turbo 2T scanner for morphometric analysis with Imagescope software.

### CAGE-seq

Cap Analysis of Gene Expression (CAGE) captures the 5′-7-methylguanosine cap of Pol II transcripts and sequences a short tag from each 5′ end, mapping transcription start sites (TSSs) at single-base resolution; tag counts at a TSS are proportional to promoter activity^17^. Libraries were prepared and sequenced by DNAFORM for H3K27M-mutant BT245, DIPGXIII and HSJ019 and their isogenic H3K27M-knockout (KO) counterparts, in two biological replicates per genotype. Reads were rRNA-filtered, then mapped to the human genome (GRCh38 primary assembly; GENCODE v33 annotation) with a two-pass strategy: BWA (retaining MAPQ ≥ 20)^18^ followed by HISAT2 for the remaining reads (retaining uniquely mapped, NH:i:1)^19^. Uniquely mapped 5′ ends define CAGE-detected TSSs (CTSSs). CTSSs were processed with the RECLU pipeline^20^ to call reproducible tag clusters (promoters) and their 10–90% interquantile ranges. Per-cluster expression (counts per million) was compared between genotypes with edgeR^21^, and promoters were annotated to GENCODE genes. For each promoter set (K27M or KO-enriched), the sequence window −200/+50 bp around its CTSSs was scanned for over-represented motifs by four de novo engines: DREME^22^, GLAM2^23^, Weeder^24^, and an additional matrix-refinement step (AMD). Enrichment of each discovered motif was scored by a binomial test of its occurrence in the foreground promoters versus a background set (200 vs 3,000 sequences). Discovered motifs were matched to known transcription factors with TomTom^25^ against JASPAR CORE 2016 (vertebrates)^26^, and motif instances were mapped with FIMO^27^. (DREME, GLAM2, TomTom and FIMO are components of the MEME Suite.)

### RNA-seq and analysis

Total RNA was extracted by TRIzol-isopropanol precipitation (ThermoFisher), and total RNA lysates were used for mRNA library preparation either by NEBNext Poly(A) mRNA magnetic isolation and the NEBNext Ultra II RNA library prep kit (NEB), or prepared and sequenced by Plasmidsaurus (RNA-Seq, 3′ end counting; PS-0006-E v1.1): polyadenylated RNA was reverse-transcribed with a UMI-containing poly(dT)VN primer, followed by second-strand synthesis, tagmentation, and amplification with unique dual indices, and sequenced on an Illumina NovaSeq X Plus with asymmetric paired-end reads yielding ∼90-nt forward-stranded reads enriched at transcript 3′ ends. For these data, reads were quality-filtered with fastp (v1.3.7), aligned to GRCh38 (GENCODEv50 Ensembl release 115) with STAR (v2.7.11b), UMI-deduplicated with UMICollapse (v1.1.0), and quantified at the gene level with featureCounts (Subread v2.1.1) over exon and 3′ UTR features with fractional assignment of multimappers. Count matrices generated in earlier experiments were obtained by transcript-level quantification with Salmon (v1.10.2)^28^ against a human GRCh38 index and aggregated to genes using the Ensembl release-110 annotation (summed NumReads), and all matrices were harmonized to a common gene-symbol namespace before cross-dataset comparison. Downstream, matrices were joined to sample metadata, restricted to protein-coding genes, integer-rounded, and filtered to genes with ≥10 counts in at least N samples, where N is the size of the smallest group; normalization, dispersion estimation, and negative-binomial Wald testing were performed with PyDESeq2 (v0.5.2, DESeq2 median-of-ratios)^29^, modeling each experimental arm separately (∼group) and, for pooled analyses, fitting a model with cell line as a blocking factor (∼cell_line + group) and, separately, a model including an interaction term (∼cell_line * group) to test cell-line dependence. Genes with Benjamini–Hochberg-adjusted P < 0.05 were considered differentially expressed (with an additional |log2 fold-change| > 1 cutoff where indicated). Variance-stabilized counts were used for principal-component analysis on the top 2,000 most variable genes (scikit-learn), and outlier samples flagged by ordination and sample–sample correlation were excluded in sensitivity analyses reported alongside full-sample results. Overlap between contrasts was summarized with four-way Venn diagrams, and transcriptome-wide similarity between perturbations was quantified from fold-change vectors as Spearman (union of differentially expressed genes) and Pearson (all tested genes) correlations plus directional concordance (percentage of jointly significant genes sharing fold-change sign), with hierarchical clustering where indicated. Preranked gene-set enrichment analysis^9^ (GSEApy v1.3.0; genes ranked by DESeq2 Wald statistic; 1,000 permutations; set size 8–500) was run against MSigDB Hallmark, KEGG, Reactome, GO Biological Process, WikiPathways, TRRUST, a curated metabolic panel, and developmental brain cell-type signatures^30^, reporting normalized enrichment scores and BH false-discovery rates and visualizing results as NES-by-FDR dot plots and running-enrichment plots with leading-edge genes annotated. Analyses used Python 3.10 with PyDESeq2, GSEApy, scikit-learn, pandas, and matplotlib.

### Immunoblotting

Whole cell lysates were prepared by scraping cell cultures or sonicating tissues in Invitrogen Novex Tris-Glycine SDS Sample Buffer diluted to 1x and supplemented with Protease Inhibitors (Roche, 1x), sodium butyrate (10 mM) and nicotinamide (20 mM). Lysates were briefly boiled, sonicated and denatured with addition of 50 mM DTT, and run on Invitrogen NuPAGE Novex 4–12% Bis-Tris gels in standard buffers, transferred to Amersham Protran 0.45 µm nitrocellulose membranes and blocked in 5% skim milk. Primary antibodies were incubated in 1% milk overnight; BCAT1 (CST 88785, 1:250), BCAT2 (CST 79764, 1:750), H3K9pr (Millipore ABE2852, 1:1000), H3K9ac (Invitrogen MA-33384, 1:1000), H4ac (Invitrogen PA1-84526, 1:1000), HSP90 (CST 4877, 1:1000), MBP (CST 83683, 1:1000), GAPDH (Invitrogen AM4300, 1:2000), H3K27M (RevMab RM192, 1:500), GFAP (CST12389, 1:500), MYC (CST 13987, 1:1000), BRD4 (abcam ab128874, 1:1000), ENL (CST 14893, 1:1000), RNA Pol II (Millipore 05-623, 1:1000), RNA Pol II S2phos (ThermoFisher A300-654A, 1:1000), S6 Ribosomal protein (CST 2217, 1:1000), Phospho-S6 Ribosomal Protein (CST 4856, 1:1000), H3 (abcam ab1791, 1:2000), followed by three 5-min washes in PBS-Tween 0.1% (PBS-T). Secondary antibodies (ThermoFisher Goat anti-Rabbit/Mouse IgG (H+L) Secondary Antibody, HRP, 1:1000) were incubated for 1 hour in 1% milk, followed by three 5-min PBS-T washes. Membrane signals were developed and imaged on an iBright CL1500 Imaging system (ThermoFisher). Acyl-modified peptides for antibody validation were obtained from Dr. Brian Strahl and generated as previously described^31^.

### CUT&RUN analysis

Reagents and protocol were based on the EpiCypher Cleavage Under Targets & Release Under Nuclease (CUT&RUN) commercial protocol. Briefly, 5×10^5^ cells per sample were dissociated, washed and bound to CUTANA Concanavalin A coated Paramagnetic Beads (EpiCypher). For mouse tumors, tissue was dissociated and nuclei were collected using the Nuclei EZ Prep Nuclei Isolation Kit (Sigma). Antibodies were bound to cells overnight using 0.5–1 µL per sample: H3K9pr (Millipore ABE2852), ENL (CST 14893), H3K4me3 (Invitrogen PA5-27029), IgG control (Thermo Fisher 02-6102), H3K27ac (Active Motif 39685), CTCF (Diagenode C15410210), H3K4me1 (CST 5326). Digestion of target chromatin used CUTANA pAG-MNase, followed by DNA collection. Libraries were generated using NEBNext Ultra II library preparation reagents using 12-14 cycles of PCR, followed by dual 0.6-0.8x size selection using AMPure XP magnetic beads. Libraries were sequenced on the Illumina NovaSeq platforms by Azenta Life Sciences. Sequencing reads were aligned with BWA^18^ to the human (hg38) or mouse (mm10) reference genome, and PCR duplicates were removed. Aligned fragments were quantified genome-wide into 10-kb bins and, for promoter-level analyses, over GENCODE-derived transcription start site windows (TSS ± 2 kb), with gene-body and intergenic bins annotated from the same models (GENCODE v38 for human, vM10 for mouse); ENCODE blacklist regions were masked where indicated. Per-bin enrichment was expressed as the log2 ratio of immunoprecipitation signal to a condition-matched or pooled IgG control after counts-per-million depth scaling, and cross-condition changes (shBCAT1 versus shNT; BCAA-restricted versus control) were computed as log2 differences. For human libraries, exogenous reference factors were applied to recover absolute occupancy changes (H3K9pr: mean mass spectrometry abundance; ENL: mean normalized chromatin fraction by immunoblot). Global sample relationships were assessed by principal-component analysis and Spearman correlation of binned signal. Regulatory-element ranking followed a ROSE-style inflection approach on IgG-normalized promoter signal to define "super" categories, and category or gene-set enrichment was tested by Fisher’s exact test with Benjamini–Hochberg correction. Group comparisons used the Mann–Whitney U test, and expression-matched permutation testing controlled for baseline expression. All figures were generated in Python with Matplotlib (with NumPy, pandas, SciPy, and cairosvg). Colormaps used perceptually uniform palettes (magma/viridis), and diverging scales were centered at zero. For publication, figures were exported as vector graphics with editable text: SVGs were written with live text elements (svg.fonttype "none") rather than outlined paths, and PDFs embedded fonts as CID TrueType subsets (pdf.fonttype 42, DejaVu Sans), so that all text remains selectable and editable in downstream vector-graphics software. Panel dimensions, color scales, and typography were standardized across figures for consistency.

### Immunofluorescence microscopy

Cells were plated in a Nunc Lab-Tek II Chamber slide system (ThermoFisher Scientific). Slides were fixed with 4% paraformaldehyde in PBS for 20 min at room temperature, followed by washing three times with PBS. Cells were permeabilized with 0.05% Triton X-100, 2% BSA, 5% normal goat serum (NGS) in PBS followed by three PBS washes. Slides were blocked with 5% NGS in PBS for 1 h, followed by overnight incubation with primary antibody in blocking solution: anti-BCAT1 (1:500), anti-BCAT2 (1:500) or anti-ENL (CST 14893, 1:500). Cells were washed three times with PBS and incubated for 1 h with 1:1000 dilution of goat anti-rabbit IgG cross-adsorbed secondary antibody, Alexa Fluor 488 (ThermoFisher Scientific) in blocking solution. Slides were washed three times in PBS and Prolong Gold antifade reagent with DAPI (Invitrogen) was applied. Airyscan images were acquired using an LSM 900 Airyscan confocal scanner mounted on an AxioObserver 7 inverted microscope with a 63x/1.4 PlanApochromat DIC oil-immersion objective lens (Zeiss, White Plains, NY). DAPI was excited with a 405 nm laser and emission was collected from 400-504 nm. Alexa Fluor 488 was excited with a 488 nm laser and emission was collected from 484-584 nm. Images were acquired in a gallium arsenide phosphide (GaAsP) PMT Airyscan detector, sequentially from longest wavelength to shortest, using bidirectional galvano scanning at a pixel size of 0.035 µm and scan zoom of 1.4. Z stacks were collected at intervals of 0.13-0.15 µm throughout the entire nucleus. Airyscan images were reconstructed by 10 iterations of joint deconvolution in Zen 3.7 software (Zeiss). Within each experiment, laser power and detector gain for each channel were kept constant for all samples. Image analysis was performed with ImageJ software.

### Isolation of chromatin-bound protein

Chromatin fractions were prepared as previously described^32^. All centrifugation steps were performed at 21,000 × g unless otherwise specified. Briefly, cells were collected, pelleted, and resuspended in cold E1 lysis buffer (50 mM HEPES (Multicell 330-050-EL), 140 mM NaCl, 1 mM EDTA, 10% glycerol, 0.5% NP-40, 0.25% Triton X-100, 1 mM DTT, 1x protease inhibitor tablet (Thermo Scientific (A32955)) using 5 volumes of buffer for 1 volume of cell pellet. The lysate was then centrifuged. The supernatant contained the cytoplasmic protein fraction. The pellet was resuspended in the same volume of E1 buffer as previously used, left on ice for 10 minutes and centrifuged. The supernatant was discarded, and the pellet was resuspended in cold E2 buffer (10 mM Tris-HCl, 200 mM NaCl, 1 mM EDTA, 0.5 mM EGTA, 1x protease inhibitor tablet) using 2 volumes of E2 buffer for 1 volume of cell pellet. The suspension was centrifuged. The supernatant contained the nuclear protein fraction. The pellet was then resuspended in the same volume of E2 buffer, left on ice for 10 minutes, and centrifuged. The pellet was then resuspended in cold E3 buffer (500 mM Tris-HCl, 500 mM NaCl, 1x protease inhibitor tablet) using the same volume as E1 buffer. The resuspended pellet was sonicated using a Diagenode Bioruptor® Pico Sonication device for 20 cycles (30s on, 30s off) providing the chromatin-bound fraction. All fractions (cytoplasmic, nuclear and chromatin-bound) were then centrifuged and the supernatant collected providing the final protein-containing solutions.

### CRISPR/Cas9 genome editing

The pSpCas9(BB)-2A-GFP (PX458) plasmid (Feng Zhang Addgene plasmid #48138)^33^ was modified to carry BCAT1-targeting guide RNAs designed with the Integrated DNA Technologies (IDT) online tool: AATGTATCGCTCTGCTGTGA and CACGGATCATATGCTGACGG. Editing was performed as previously described^33^. Plasmids were transfected into cells using Lipofectamine 3000 (Thermo Fisher Scientific) and, 72 hours post-transfection, single GFP-positive (GFP⁺) cells were sorted by fluorescence-activated cell sorting (FACS) into 96-well plates to facilitate clonal selection. Complete loss of BCAT1 protein was validated by immunoblotting.

### Clonogenic assay

Cells were plated in 24 well plates (500 cells/well) and cultured in standard media for 14 days. Cell viability was measured using alamarBlue Cell Viability Reagent (ThermoFisher) and absorbance of media was measured at 570 and 600 nm, and viability was calculated according to the manufacturer’s protocol. Cells were fixed in 10% formalin, washed in PBS, and stained in 0.1% crystal violet, followed by imaging.

### Acyl-CoA analysis

Acyl-CoAs were measured by liquid chromatography–high-resolution mass spectrometry as previously described in detail^34^. Briefly, samples of approximately 10 million cells were quenched in 1 mL 10% (w/v) trichloroacetic acid in water for extraction. Samples were homogenized by using a probe tip sonicator in thirty 0.5-s pulses, then centrifuged at 17,000 × g for 10 min at 4 °C. Supernatant was purified by solid phase extraction (SPE) cartridges (Oasis HLB 10 mg, Waters) that were conditioned with 1 mL of methanol and 1 mL of water. Acid-extracted supernatants were loaded onto the cartridges and washed with 1 mL of water. Acyl-CoAs were eluted with 1 mL of 25 mM ammonium acetate in methanol and evaporated to dryness under nitrogen. Samples were resuspended in 50 µL of 5% (w/v) 5-sulfosalicylic acid and 20 µL injections were analyzed on an Ultimate 3000 UHPLC using a Waters HSS T3 2.1 × 100 mm, 3.5 µm column coupled to a Q Exactive Plus (Thermo). The analysts were blinded to sample identity during processing and quantification. Data were analyzed using Tracefinder 5.1 (Thermo) integrating the area under the curve for the predominant M+H ion of each isotopologue in positive ion mode and a 5 ppm window; isotopologue enrichments supplied with the dataset were normalized for natural isotope abundance against unlabeled control samples acquired in the same batch using FluxFix^35^.

All isotopologue distributions reported in **Figure 4** and **Figure S4** were re-derived from the raw peak areas rather than taken from the supplied enrichment tables. For each batch, cell line and acyl-CoA species, the mean isotopologue vector of the unlabeled control samples of that batch was normalized to unit sum and used to construct a lower-triangular convolution matrix; each sample’s measured vector was deconvolved against it by non-negative least squares (scipy.optimize.nnls^7^) and rescaled to 100%. The first batch was corrected against line-matched unlabeled controls; the second batch contains unlabeled controls for DIPGXIII only, and these were applied to both DIPGXIII and BT245 samples of that batch, natural abundance being a property of the molecule rather than of the cell line. The two corrections agreed at Pearson r = 0.94 across 4,025 paired values, with a median absolute difference of 0.09 percentage points in the second batch and 0.33 in the first. A limit of quantitation was set empirically for each batch and species as the mean + 2 SD of the M+1 to M+5 signal in the unlabeled controls, giving a working threshold of 1.0%. Crotonoyl-CoA, 2-methyl-2-pentenoyl-CoA, lactyl-CoA and acetoacetyl-CoA exceeded this threshold in unlabeled cells (7.3–80.7%) and were excluded from all analyses; valeryl-CoA was retained in the second batch (ceiling 1.1%) and excluded from the first (ceiling 6.3%).

M+1 isotopologues were excluded from every comparison. They are species-independent, they track acetyl-CoA M+1 across conditions, they appear in species that cannot acquire a single tracer carbon, and they are present only with the two ¹⁵N-containing tracers (valine and leucine, 2.2–9.8%) and not with the ¹³C-only isoleucine tracer (0.3–1.0%, indistinguishable from unlabeled controls), identifying them as ¹⁵N on the coenzyme A backbone rather than as BCAA carbon. Enrichment is therefore reported as the percentage of a species’ pool carried by its carbon-skeleton isotopologue: M+5 for C5 acyl-CoAs, M+4 for isobutyryl-CoA, M+3 for propionyl-CoA and succinyl-CoA, and M+2 for acetyl-CoA and for species labeled through an acetyl unit.

Abundance comparisons (**Figure 4C** and 4D) use the summed peak area across all isotopologues of a species, divided by the total coenzyme A pool of the same sample, defined as free CoASH plus the eight quantifiable acyl-CoA species with valeryl-CoA excluded. This denominator was used because cell recovery differed between the shNT and shBCAT1 arms (total CoA signal 0.31-fold of control, p = 1 × 10⁻⁸) and no protein measurement was available for these lysates; free CoASH is not a valid loading reference in that comparison, since its own share of the pool falls from 5.5% to 3.7% (p = 1.5 × 10⁻⁵) and dividing by it removes the loading difference twice. Enrichment, being a ratio within a single species, is unaffected by loading. In **Figure 4D**, values are additionally rescaled so that the shNT mean equals 1.00 at each node.

Unless stated otherwise, comparisons are Welch’s unequal-variance two-tailed t-tests on n=5 biological replicates per group within a single tracer, and p values are unadjusted. In **Figure 4D** two p values are reported per node, one on the normalized pool and one on the natural-abundance-corrected isotopologue percentage. Where the non-negative least-squares correction returns 0.00% in every replicate of a group, as for cytosolic HMG-CoA M+2 in the knockout arm of **Figure S4A**, the value lies at the detection boundary rather than being a measurement, and the accompanying p value is reported for completeness only. Processing used Python 3.10 with NumPy^11^, pandas^12^ and SciPy^7^.

### Histone proteomics

Histone extraction and digestion: Histone proteins were extracted from the pellet as described^36^. Briefly, histones were acid-extracted with chilled 0.2 M sulfuric acid (5:1, sulfuric acid:pellet) and incubated with constant rotation for 4 h at 4 °C, followed by precipitation with 33% trichloroacetic acid (TCA) overnight at 4 °C. Then, the supernatant was removed and the tubes were rinsed with ice-cold acetone containing 0.1% HCl, centrifuged and rinsed again using 100% ice-cold acetone. After the final centrifugation, the supernatant was discarded and the pellet was dried using a vacuum centrifuge. The pellet was dissolved in 50 mM ammonium bicarbonate, pH 8.0, and histones were subjected to derivatization using 5 µL of deuterated (D10) propionic anhydride and 14 µL of ammonium hydroxide (all Sigma Aldrich) to maintain the pH at 8.0. The mixture was incubated for 15 min and the procedure was repeated. Histones were then digested with 1 µg of sequencing grade trypsin (Promega) diluted in 50 mM ammonium bicarbonate (1:20, enzyme:sample) overnight at room temperature. Derivatization reaction was repeated to derivatize peptide N-termini. The samples were dried in a vacuum centrifuge.

Sample desalting: Prior to mass spectrometry analysis, samples were desalted using a 96-well plate filter (Orochem) packed with 1 mg of Oasis HLB C-18 resin (Waters). Briefly, the samples were resuspended in 100 µL of 0.1% TFA and loaded onto the HLB resin, which was previously equilibrated using 100 µL of the same buffer. After washing with 100 µL of 0.1% TFA, the samples were eluted with a buffer containing 70 µL of 60% acetonitrile and 0.1% TFA and then dried in a vacuum centrifuge.

LC-MS/MS Acquisition and Analysis: Samples were resuspended in 10 µL of 0.1% TFA and loaded onto a Dionex Ultimate 3000 RSLC (Thermo Scientific), coupled online with an Orbitrap Fusion Lumos (Thermo Scientific). Chromatographic separation was performed with a two-column system, consisting of a C-18 trap cartridge (300 µm ID, 5 mm length) and a picofrit analytical column (75 µm ID, 25 cm length) packed in-house with reversed-phase ReproSil-Pur C18-AQ 3 µm resin. Peptides were separated using a 30 min gradient from 1-30% buffer B (buffer A: 0.1% formic acid, buffer B: 80% acetonitrile + 0.1% formic acid) at a flow rate of 300 nl/min. The mass spectrometer was set to acquire spectra in a data-independent acquisition (DIA) mode. Briefly, the full MS scan was set to 300-1100 m/z in the orbitrap with a resolution of 120,000 (at 200 m/z) and an AGC target of 5 × 10⁵. MS/MS was performed in the orbitrap with sequential isolation windows of 50 m/z with an AGC target of 2 × 10⁵ and an HCD collision energy of 30.

Histone peptides raw files were imported into EpiProfile 2.0 software^37^. From the extracted ion chromatogram, the area under the curve was obtained and used to estimate the abundance of each peptide. To calculate the relative abundance of post-translational modifications (PTMs), the sum of all different modified forms of a histone peptide was considered as 100% and the area of the particular peptide was divided by the total area for that histone peptide in all of its modified forms. The relative ratio of two isobaric forms was estimated by averaging the ratio for each fragment ion with different mass between the two species.

### Dietary modulation analysis

In accordance with University of Pittsburgh Animal Care and Use Committee (IACUC) (26058336, PI: Agnihotri), 2HIT or 4HIT cells were injected intracranially into 6- to 8-week-old male and female C57Bl6-J mice. For diet studies, mice were primed on diet for 14 days pre-injection. The full composition of the control and BCAA-restricted diets is provided in sheet D1_Diet_Composition of the source data file BCAT1_SourceData_Metabolon_AcylCoA.xlsx. A single-cell suspension of 150,000 cells (75,000 cells per µL) was injected into the midbrain/pons of mice using a Quintessential Stereotaxic Injector (Stoelting, cat#53311), in a total volume of 2 µL at an injection rate of 0.5 µL/min using the following coordinates relative to the junction of the lambda suture serving as the 0 point (coordinates in mm: x = 1, y = 0.8, z = 3.7). Post injection, pain management was provided by administration of meloxicam (2 mg/kg) every 12 hours for 48 hours post-surgery. In agreement with IACUC protocol, mice were closely monitored for signs of distress, neurological decline, or sensitivity to diet. At signs of distress, mice were euthanized, and brains were extracted for formalin fixed paraffin embedded (FFPE) histology or flash frozen in liquid nitrogen for transcriptomic analysis.

### Xenograft single cell RNA-seq analysis

scRNA-seq libraries from HSJ019 H3.3K27M patient-derived xenografts and isogenic K27M-knockout (K27M-KO) counterparts (two K27M, three K27M-KO) were aligned with CellRanger to a joint hg19+mm10 reference^38^; human tumor cells (>75% UMIs on hg19) passing per-library quality control were normalized to 10,000 UMIs per cell and log-transformed in Scanpy^39^. All libraries were pooled, and 2,000 highly variable genes, PCA (50 components), and Harmony^40^ batch correction on sample yielded the graph used for UMAP^41^, Leiden clustering^42^, and diffusion pseudotime^43^ rooted at the cell with the highest radial-glia module score. Cells were scored against developmental-atlas lineage signatures (Jessa et al.) using control-gene-corrected module scores^44^ and assigned the argmax lineage; the shared UMAP was split by genotype and hexbins colored by majority label. For BCAA-catabolism genes and BCAT1/BCAT2, log-normalized expression was averaged in 20 pseudotime bins per genotype, z-scored per gene across both genotypes jointly, and clustered (average linkage, correlation distance), with genotype log2 fold-changes from library-level pseudobulk PyDESeq2^45^ (K27M vs K27M-KO).

### Single cell RNA-seq (mouse IUE)

Single-nucleus RNA-sequencing (snRNA-seq) data for the murine H3K27M diffuse midline glioma models (K27M;PDGFRA-WT;*Trp53* [“KPP”] and K27M;*Fgfr1*;*Nf1* [“KNF”]) originated from McNicholas et al. (2023) and were obtained as a Harmony-integrated^40^ Seurat object processed by the Kleinman laboratory (five biological replicates, 78,060 nuclei), which was updated to Seurat v5.5.1^46^. Nuclei were labeled by transcriptional identity: shared-nearest-neighbor clusters (resolution 0.5) were scored against curated central-nervous-system and tumor-microenvironment marker gene sets with Seurat’s AddModuleScore, and each cluster was assigned to its best-matching cell type and collapsed into seven categories: oligodendrocyte-precursor cells (OPC; inclusive of transcriptionally OPC-like nuclei irrespective of proliferation), cycling, oligodendrocyte, astrocyte, neuronal, immune (microglia/macrophage/T-cell), and vascular/stromal. Two interferon-high clusters (4,909 nuclei) were designated “unresolved” and excluded, leaving 73,151 nuclei. In the cell-identity panel, nuclei were displayed on the pre-computed Harmony UMAP embedding at equal aspect ratio and colored by assigned cell type using a colorblind-safe categorical palette. For the fatty-acid-metabolism panel, per-nucleus fatty-acid-metabolism activity was quantified with UCell v2.14.0^47^, a rank-based signature-scoring method robust to differences in sequencing depth, using the HALLMARK_FATTY_ACID_METABOLISM gene set from the MSigDB Hallmark collection^48^ mapped to mouse orthologs via msigdbr v26.1.0; per-nucleus scores were then Z-scored across the 73,151 retained nuclei and represented in two ways: as the hexbin-averaged mean Z-score on the UMAP (diverging color scale clipped to ±1 SD) and as per-cell-type violin distributions ordered by mean, with the median and mean indicated. All figures were rendered in Python using Matplotlib v3.9.4^13^.

### Profiling genes in gliomas and normal human brain single-cell atlases

For embryonic single-cell data, raw UMI counts from Zeng et al. (Cell Stem Cell 2023; GEO GSE155121; 463,304 cells; 10x Genomics 3′; post-conceptional weeks [W] 3–12; whole body/head W3–W8, whole brain W9–W12)^49^ were filtered to cells with ≥500 detected genes, ≤20% mitochondrial reads and total UMIs below the per-sample 99.5th percentile (446,689 cells), then normalized (10,000 counts per cell, log1p). Cells were clustered in scanpy (Python): 50-component PCA on 2,768 highly variable and lineage-marker genes, Harmony integration by sample, a 15-nearest-neighbor graph and Leiden clustering (resolution 1.0). The 40 clusters were annotated from canonical markers, and one doublet cluster was excluded. Annotations were confirmed by nearest-neighbor label transfer from the Xu et al. CS12–16 embryo atlas (Nat Cell Biol 2023; GEO GSE157329)^50^, which agreed with the marker-based labels for 87–98% of cells in major lineages. OPCs were defined as PDGFRA+ OLIG2+ cells within neural-progenitor clusters of W9–W12 brain samples (n=511; 96% OLIG1+, 80% NKX2-2+). BCAT1 and BCAT2 were quantified as pseudobulk counts per million (summed gene UMIs / summed total UMIs × 10⁶) per cell type and week; groups with <50 cells (heatmaps) or <300 cells (bar plots) were omitted.

For pseudotime tracing, single-nucleus RNA-seq of human neocortex from Velmeshev et al. (Science 382:eadf0834, 2023; raw data NeMo Archive nemo:dat-3ah9h9x) was obtained as the processed count matrix from CZ CELLxGENE Discover (collection bacccb91-066d-4453-b70e-59de0b4598cd). Nuclei annotated as oligodendrocyte precursor cells (OPC) or oligodendrocytes were retained; nuclei with fewer than 800 UMIs or 400 detected genes, and genes detected in fewer than 10 nuclei, were removed, leaving 63,135 nuclei (28,647 OPC; 34,488 oligodendrocyte) and 15,576 genes. Counts were normalized to the median library size and log1p-transformed, and the 2,000 most dispersed genes were used for principal-component analysis (50 components), from which a k-nearest-neighbor graph (k = 15) and diffusion pseudotime were computed, rooted at the OPC extreme and oriented OPC→oligodendrocyte (confirmed by PDGFRA/CSPG4 and PLP1/MBP/MOBP). Cells were grouped into equal-frequency pseudotime bins and, per bin, pseudobulk CPM for each gene was computed by pooling raw counts and dividing by the summed library size (×10^6); heatmap values are the z-score of log1p(pseudobulk CPM) across bins.

To inspect the expression and detection of genes across the malignant cells of glioma subgroups, three different published datasets were used: Chen et al. 2020^51^, Jessa et al. 2022^30^, and Johnson et al. 2021^52^. Malignant cells of IDH samples from the Johnson et al. 2021 dataset were reannotated to have concordant brain cell type labels as the other glioma samples from the other datasets. To reannotate these samples we implemented CoRAL (v4.0.1; https://github.com/fungenomics/CoRAL), a consensus mapping pipeline using an ensemble of machine learning methods trained on a human brain 1^st^ trimester developmental reference^53^. The brain developmental reference was trained using the RNA profiled cells, downsampling to a maximum of 400 cells per category of the authors’ original annotation “ClusterName”, and filtering categories with fewer than 100 cells. Labels from author metadata category “Class” were used for the annotation. Nine different annotation tools were benchmarked and trained on this reference: SciBet^54^, ACTINN^55^, SingleR^56^, singleCellNet^57^, scClassify^58^, scANVI^59^, Symphony^60^, Seurat and Support Vector Machines. Benchmarking was conducted with a fivefold cross validation using the average of F1 scores across labels as readout. The predictions of each of these tools were combined into a weighted consensus score using the CAWPE algorithm^61^ where the weights assigned to each tool were determined on their individual benchmarking performance. Each cell in the query data was assigned a final label based on the label with the highest consensus score.

To examine the expression and detection of genes in normal human brain development, four different atlases were downloaded as published: Mannens et al. 2025 (Whole Brain, 1^st^ trimester), Velmeshev et al. 2023 (Cortex; 2^nd^ trimester to Adulthood), Kim et al. 2023 (Thalamus; 2^nd^ trimester), Wang et al. 2025 (Cortex; 1^st^ trimester to Adolescence). Before profiling genes across the atlases, filtering of cells was performed in each atlas. The Velmeshev atlas combined cells from previously published datasets along with newly sequenced cells for their study. To avoid batch related effects in gene expression profiles, we restricted the analysis to cells that were sequenced for their study. Similarly, the Mannens and Kim atlases contain cells processed with a combination of technologies, thus we restricted the analysis to cells processed with scMultiome technology in the Mannens and snRNA-seq in the Kim atlas. Finally, in all atlases we focused on cells corresponding to the glial lineage.

